# Transfer mulching modifies soil-plant water relations and crop resource-use efficiency

**DOI:** 10.64898/2026.12.22.776095

**Authors:** Lennart George, Matthew Suomi, Christoph-Martin Geilfus, Jana Zinkernagel

## Abstract

Mulch effects on hydraulic relations within the soil-plant-atmosphere continuum depend on mulch type, climate, and soil properties. Transfer mulches differ from conventional mulches in nutrient inputs and degradation rates. This study examined grass-clover in pointed cabbage (2025; C:N 29.2; N_total_ 1.45%) and rye-vetch in leek (2026; C:N 19.7; N_total_ 2.29%) in a lysimeter trial. Lysimeters tracked water fluxes and microclimate (matrix potential [ψ_m_], volumetric water content [VWC], soil temperature, and crop evapotranspiration [ETc]), while soil chemistry, hydraulic conductivity (Ku) and leaf gas exchange were assessed in surrounding field plots. Biomass and total N were measured across both setups. Mulched and unmulched treatments were compared in a randomized complete block design (n = 5). Mulch effects on ETc varied within and across seasons, depending on evaporative demand and mulch material. Effects were strongest shortly after application and weakest towards harvest, likely reflecting mulch degradation. Crop water-use efficiency (WUEc) increased through higher yield under grass-clover in 2025 and lower ETc under rye-vetch in 2026. Despite higher soil moisture and stomatal conductance, photosynthesis remained largely Rubisco-limited, as indicated by significantly higher ci under mulch. Mulching increased plant-available water through higher Ku, lower T_soil_ and presumably reduced soil evaporation, while leaf-level transpiration showed no evidence of suppression. Higher nitrogen use efficiency and crop water productivity were observed under grass-clover in 2025 compared to rye-vetch in 2026. Transfer mulch application alone may have limited long-term effects on soil water relations, whereas incorporation may improve water retention through enhanced soil structure.

**Highlights:**

- Mulch effects on soil water availability varied between topsoil and deeper layers across years.
- Mulching increased near-saturated hydraulic conductivity during cultivation.
- Climate water balance and mulch persistence shaped seasonal ETc reductions.
- WUE_c_ gains reflected biomass increases in one year and ETc reductions in the other.
- Improved water availability did not consistently increase crop yield.

**Graphical abstract:** 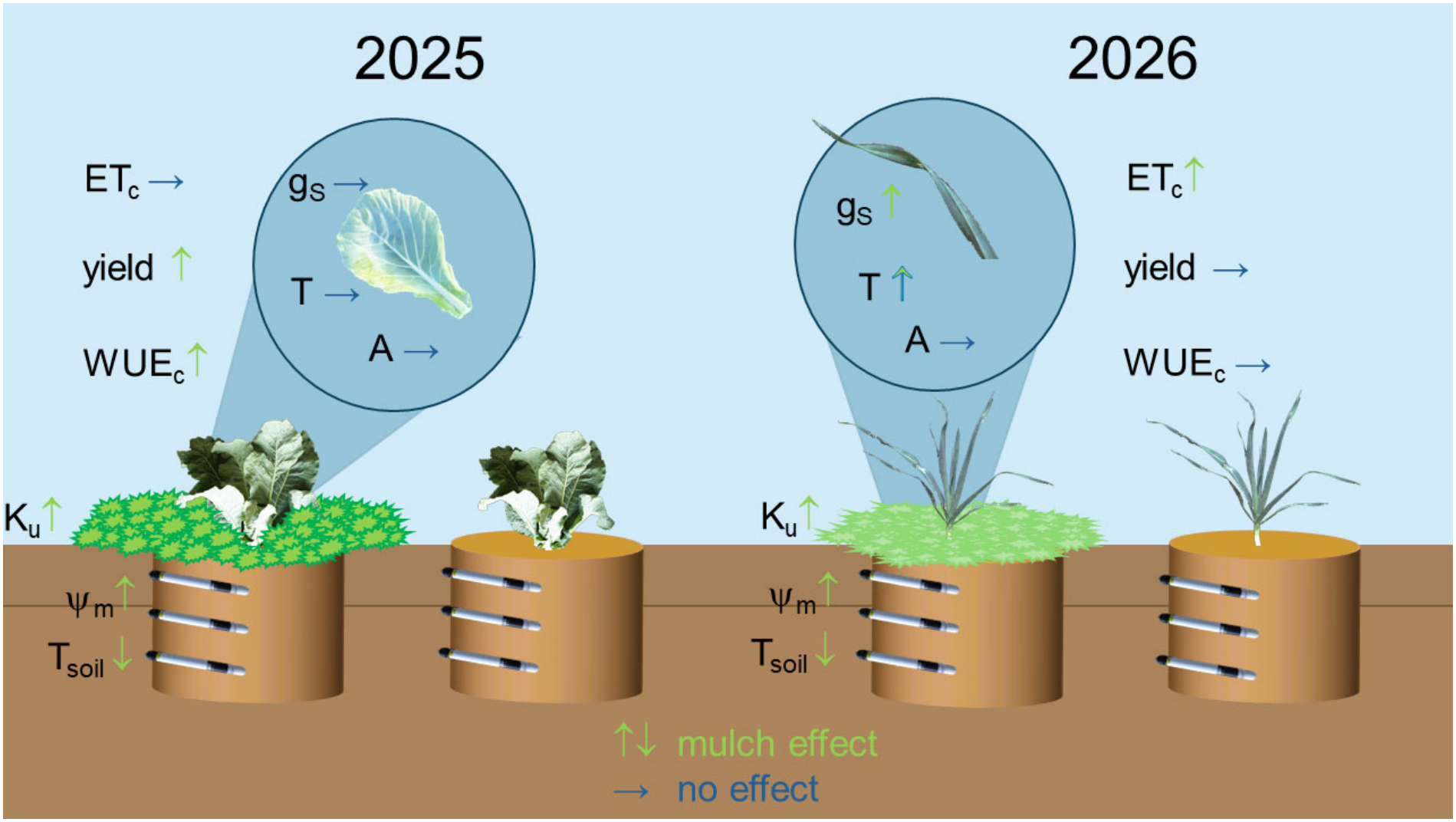

## 1 Introduction

Climate change is increasingly affecting agricultural production through rising temperatures, altered precipitation patterns, and a greater likelihood of compound heat and drought events (Lee et al., 2023). These developments increase the risk of production losses and water scarcity, highlighting the need for adaptation strategies that improve cropping system resilience. Intensive vegetable production is particularly dependent on reliable water and nutrient availability. Consequently, soil management practices that improve soil water availability and reduce unproductive water losses are becoming increasingly important.

Maintaining soil surface cover through mulching is an important strategy for conserving soil and water resources. Organic mulches protect the soil surface against raindrop impact and erosion (Fan et al., 2023) and can modify soil hydraulic properties, including infiltration, porosity, and aggregate stability (Jordán et al., 2010; Mulumba and Lal, 2008; Rossi et al., 2024). These changes may improve soil water storage and water movement through the soil profile. However, hydraulic responses depend on soil characteristics, mulch material, application rate, and environmental conditions (Liao et al., 2021; Wang et al., 2023; Wang et al., 2022a; Wang et al., 2022b), and may change over time due to mulch decomposition and soil management (Fér et al., 2022). Thus, the effects of organic mulching on soil hydraulic functioning need to be evaluated under specific cropping conditions.

Organic mulches also influence water dynamics within the soil-plant-atmosphere continuum (SPAC). By reducing solar radiation reaching the soil surface and modifying heat and water vapour exchange, they can moderate soil temperature fluctuations and reduce direct soil evaporation. The effects on soil evaporation and crop evapotranspiration (ETc) depend on mulch material, soil coverage, and crop development, with the greatest potential for reducing soil evaporation during early crop development (Ramos et al., 2024). However, reduced soil evaporation does not necessarily translate into lower ETc, as improved soil water availability may support greater crop transpiration. Consequently, assessing mulching effects requires consideration of both soil water dynamics and plant physiological responses. Field studies have demonstrated increased soil moisture and moderated soil temperature fluctuations under organic mulches in vegetable production (Dix et al., 2024), although the consequences for crop water use and productivity remain variable.

Transfer mulch, also referred to as cut-and-carry mulch, involves harvesting plant biomass from a separate production area and applying it to the soil surface of a receiving crop. Legume-grass mixtures combine soil protection with the transfer of organic matter and nutrients. Unlike living mulches, transferred biomass does not directly compete with the crop for water, light, or nutrients. However, nitrogen release during decomposition depends on residue composition, particularly the carbon-to-nitrogen ratio (C:N ratio), and environmental conditions. Katroschan and Hirthe (2024) demonstrated that nitrogen mineralization from surface-applied cut-and-carry biomass depends on residue characteristics and application rate. Thus, transfer mulch represents both a soil-covering practice affecting water dynamics and a potential nutrient source. Its agronomic effects depend on the interaction between soil hydraulic properties, water availability, nutrient supply, and crop physiological responses. Improved soil moisture does not necessarily translate into increased yields, as crop responses also depend on water stress sensitivity and nitrogen availability (Biswas et al., 2022; Hefner et al., 2026).

Despite increasing interest in organic mulching, knowledge gaps remain regarding the integrated effects of transfer mulch on soil hydraulic properties, water fluxes, and crop resource-use efficiency under field conditions. In particular, the relationships between near-saturated hydraulic conductivity, soil water availability, and seasonal water losses remain insufficiently understood in vegetable cropping systems. Recent lysimeter-based research has demonstrated the importance of seasonal soil water dynamics and their interactions with evapotranspiration, percolation, and nitrogen leaching in vegetable production systems (Schmidt and Zinkernagel, 2026).

Furthermore, the potentially contrasting responses of soil evaporation and crop transpiration have rarely been evaluated together with plant physiological parameters. Combining soil hydraulic measurements with continuous monitoring of soil water content, soil temperature, and water fluxes using weighing lysimeters provides an opportunity to investigate these interactions under field conditions (Groh et al., 2020; Schmidt and Zinkernagel, 2026). Linking these measurements with plant gas exchange, nitrogen characteristics, and crop yield further enables an integrated assessment of water- and nitrogen-use efficiency.

To address these knowledge gaps, this study investigated the effects of organic transfer mulch on soil-plant-water interactions and crop performance in an open-field vegetable cropping system over two consecutive growing seasons. Specifically, we aimed to determine how transfer mulch (i) modifies soil hydraulic properties, soil water availability of plants, and temperature; (ii) alters soil water fluxes and evapotranspiration in relation to plant physiological responses, particularly stomatal gas exchange; and (iii) affects crop productivity and water- and nitrogen-use efficiencies. Mulched and unmulched treatments were compared during pointed cabbage (*Brassica oleracea* var. *capitata* f. *alba*) cultivation in 2025 and leek (*Allium ampeloprasum* L.) cultivation in 2026. Measurements included continuous monitoring of water supply, weather conditions, soil water content, soil matric potential, evapotranspiration, and soil temperature in field-installed weighing lysimeters; periodic measurements of soil hydraulic conductivity and stomatal gas exchange; and assessments of soil and mulch nitrogen contents, soil texture, crop biomass, and water- and nitrogen-use efficiencies.

## 2 Materials and Methods

### 2.1 Experimental design and Crop Management

The two-year, single-factor experiment followed a randomized complete block design with five blocks, comparing an unmulched control with transfer mulch application. Each block contained one plot per treatment, resulting in ten plots, each equipped with a weighing lysimeter. Measurements made within a lysimeter were distinguished from those made in the surrounding field plot.

Pointed cabbage (*Brassica oleracea* var. *capitata* f. *alba*, ‘Tourima F1’, Rijk Zwaan, De Lier, the Netherlands) was transplanted on 15 May 2025 after incorporation of a phacelia cover crop from the previous winter. Leek (*Allium ampeloprasum* L., ‘Floccus F1’, Rijk Zwaan) was transplanted on 15 April 2026 following winter vetch. Row spacing was 0.40 m in both years. Within-row spacing was 0.35 m for pointed cabbage and 0.12 m for leek. Plots measured 7 × 15 m (105 m²) with nine east-west oriented planting beds each. Standard beds were 1.20 m wide, and beds containing lysimeters were 2.00 m wide. Harvesting took place on 5 August 2025 and 4 August 2026 in the surrounding field, and on 14 August 2025 and 15 July 2026 in the lysimeter plots.

For the first trial year, grass-clover (Rotklee-Gras 86, Camena Samen, Lauenau, Germany, 1:1 clover to grass ratio) was sown on 19 August 2024. This was cut, chopped, and applied to the previously planted experimental field on 28 May 2025 in a 0.15 m layer. In the second year, winter rye-vetch (Wickroggen I, Camena Samen, 7:3 rye to vetch ratio) was sown on 8 October 2025, then cut and applied in two portions 28 April and 5 May 2026, resulting in a total mulch layer of 0.12 m. The elemental composition and C:N ratios of both transfer mulch materials are summarized in **Fehler! Verweisquelle konnte nicht gefunden werden.**. Date of mulch application was considered to be the temporal baseline for all analyses. Therefore, days after mulching (DAM) were counted from 28 May 2025 and 28 April 2026 (DAM 0) respectively.

### 2.2 Experimental Conditions

The experiment was conducted at the experimental site of Hochschule Geisenheim University (HGU), Geisenheim, Germany (49°58′58.9″N, 7°57′24.1″E). The location has a mean annual air temperature of 11.0°C and mean annual precipitation of 526.5 mm.

The soil at the experimental site is classified as loamy sand, with mean sand, silt, and clay contents of 52.9%, 29.9%, and 16.5%, respectively, across the 0-0.30 m soil layer, as determined in April 2026. Initial soil chemical properties were assessed before crop establishment in both growing seasons. In 2025, soil samples were collected from the 0-0.30 m layer, whereas in 2026, samples were collected separately from depths of 0-0.15 m and 0.15-0.30 m. Mean chemical properties of the topsoil (0-0.30 m) are summarized in Table 2. Plant-available phosphorus (P_2_O_5_) and potassium (K_2_O) were extracted using calcium-acetate-lactate (CAL), available magnesium (Mg) and soil pH were determined in CaCl_2_ extracts, and total C and N were measured by dry combustion. Initial available P concentrations fell into soil nutrient status class E (“very high”), whereas K concentrations fell within the optimal class C (“medium”), according to the German VDLUFA classification framework (Baumgärtel et al., 1999; Wiesler et al., 2018).

**Table 1:** Mean total carbon (C), total nitrogen (N), carbon-to-nitrogen (C:N) ratio, and calculated organic matter content of grass-clover (2025) and rye-vetch (2026) biomass used as transfer mulch (n = 8 per year)

| Parameter | Grass-clover (2025) | Rye-vetch (2026) |
|---|---|---|
| Total carbon (%) | 41.98 | 43.37 |
| Total nitrogen (%) | 1.45 | 2.29 |
| C:N ratio | 29.18 | 19.67 |
| Organic matter (%) | 72.47 | 74.77 |

**Table 2:** Initial soil chemical properties (0-0.30 m soil depth) of the experimental field, determined as mixed sample for all plots before cultivation in 2025 and 2026

| Parameter | Unit | 2025 | 2026 |
|---|---|---|---|
| pH | - | 7.57 | 7.59 |
| EC | dS m<sup>-1</sup> | 0.077 | 0.078 |
| P<sub>2</sub>O<sub>5</sub> | g kg<sup>-1</sup> | 0.87 | 0.82 |
| K<sub>2</sub>O | g kg<sup>-1</sup> | 0.23 | 0.24 |
| Mg | g kg<sup>-1</sup> | 0.12 | 0.14 |
| CaCO<sub>3</sub> | % | 3.30 | 1.51 |
| Total C | g kg<sup>-1</sup> | 12.89 | 13.54 |
| Total N | g kg<sup>-1</sup> | 0.74 | 0.78 |
| Organic C | g kg<sup>-1</sup> | 8.93 | 11.72 |
| Organic matter | g kg<sup>-1</sup> | 15.40 | 20.21 |
| C:N ratio |  | 12.12 | 15.14 |

### 2.3 Lysimeter System

The experimental facility comprises ten weighing medium lysimeters installed in 2022 (JR-AquaConSol GmbH, Graz, Austria). Each lysimeter contains an undisturbed soil monolith collected from and subsequently reinstalled within the experimental field, with a diameter of 0.80 m, a surface area of 0.50 m², and a depth of 0.60 m. Capacitive sensors (SMT100, Trübner GmbH, Neustadt, Germany) measure VWC (Vol.%) and soil temperature (°C), and tensiometers (TEROS 32, METER Group, Pullman, WA, USA) measure ψ_m_ (kPa) at 0.20, 0.35 and 0.50 m, respectively. Lysimeter mass is monitored using three load cells (Type 3510, Zelo GmbH, Heppenheim, Germany). Five ceramic suction cups (SK48-300, METER Group, Pullman, WA, USA) installed at the base of each lysimeter enable controlled water exchange with a separate drainage reservoir. The lower boundary condition is regulated by adjusting water exchange through the suction cups according to ψ_m_ measurements at 0.50 m depth within the lysimeters and at reference positions in the surrounding field soil. Volumetric water content and soil temperature (T_soi_l) at all three depths, as well as ψ_m_ at 0.20 and 0.35 m, are recorded at 10-minute intervals. The ψ_m_ at 0.50 m within the lysimeters and at the field reference positions, along with lysimeter and drainage reservoir masses, are recorded at one-minute intervals. Changes in lysimeter and drainage reservoir mass are used to determine water balance components, including evapotranspiration, using the AWAT (Adaptive Window and Adaptive Threshold) filtering approach (Peters et al., 2014).

### 2.4 Fertilization and Irrigation

Fertilization was managed in accordance with the German Fertilizer Ordinance (BMEL, Federal Ministry of Food and Agriculture, 2017) Nitrogen (N) fertilization was determined using the N_min_ method, balancing crop-specific N requirements with prevailing mineral soil N content and estimated N supply through mineralization. Target N requirements were 245 kg N ha⁻¹ for pointed cabbage in 2025 and 228 kg N ha⁻¹ for leek in 2026 (Feller, 2007). For mulched plots, mineral N fertilization was further adjusted according to the expected N delivery from the applied mulch material, considering its C:N ratio and potential mineralization dynamics (*Nygaard Sorensen* and *Thorup-Kristensen*, 2011; *Gomes* et al., 2026; *Katroschan* and *Hirthe*, 2024). In 2025, mineral N fertilization was not reduced, as the relatively wide C:N ratio (29.2) of the mature grass-clover biomass indicated limited short-term net N availability. In contrast, the narrower C:N ratio (19.7) of the rye-vetch mulch applied in 2026 was considered indicative of greater N mineralization potential. Accordingly, the calculated mineral N fertilizer requirement was reduced by 30% of the total N supplied through the mulch material. In both years, mineral N was supplied as calcium ammonium nitrate (27% N).

Because baseline soil P_2_O_5_ concentrations were in soil nutrient status class E (’very high’), no mineral phosphorus fertilizer was applied in either year in accordance with VDLUFA recommendations and the German Fertilizer Ordinance, whereas potassium and magnesium were fertilized according to crop demand.

Irrigation was applied using a nozzle-equipped irrigation trolley at the same rate to both treatments. Irrigation events were triggered when ψ_m_ at 0.20 m fell below -20 kPa in at least three of the five field plots of either treatment. Individual irrigation amounts were calculated to replenish the soil water content to 90% of the plant-available water (PAW) in the respective rooted soil layers, according to the respective crop’s growth stage as described in the Geisenheim Irrigation Scheduling (Olberz et al., 2018). In 2025, a three-day interruption in sensor data transfer starting at DAM 23 during a period of high water demand delayed scheduled irrigation by three days across both treatments, after which normal irrigation scheduling resumed.

### 2.5 Weather conditions and water supply

Daily mean air temperature and precipitation were obtained from the weather station at Geisenheim. The climate water balance (CWB) was calculated by summing daily precipitation minus FAO-56 reference evapotranspiration from planting onwards (Allen et al., 1998). On days with ≤0.1 mm of rain, irrigation was estimated as the excess of mean lysimeter water input over rainfall when both the treatment mean and at least three individual lysimeters per treatment exceeded 0.5 mm of input.

### 2.6 Plant and Soil Measurements during Cultivation

#### 2.6.1 Plant Measurements

Leaf gas exchange was measured using a portable gas exchange system (GFS-3000, Heinz Walz GmbH, Effeltrich, Germany) during six measurement campaigns per year (DAM 36-85 in 2025 and DAM 56-91 in 2026). One plant was randomly selected per experimental plot (*n* = 5 per treatment), and the youngest fully expanded leaf was clamped into a measurement cuvette with an area of 8 × 10⁻⁴ m². The cuvette was conditioned to a temperature of 27 °C, a flow rate of 0.75 × 10⁻³ mol s⁻¹ and a relative humidity of 40% and 60% in 2025 and 2026, respectively. As the target relative humidity could not consistently be maintained, actual relative humidity averaged 43.4 ± 6.2% in 2025 and 68.4 ± 5.0% in 2026, with corresponding vapor pressure deficit (VPD) settings of 22.0 ± 4.2 and 15.7 ± 4.0 Pa kPa⁻¹, respectively. Photosynthetic photon flux density (PPFD) was set to 2,000 µmol m⁻² s⁻¹ at a reference CO₂ concentration of 430 µmol mol⁻¹, except during the first measurement campaign in 2025, when PPFD was set to 1,000 µmol m⁻² s⁻¹ and the reference CO₂ concentration averaged 379 µmol mol⁻¹. Net CO₂ assimilation rate (A), transpiration rate (T) and, intercellular CO_2_ (c_i_) stomatal conductance (gₛ) were recorded following an adaptation period of approximately 10-30 min, once the differential CO₂ and water vapor signals had stabilized. As cuvette relative humidity and VPD differed between years, the measurement conditions were not fully comparable between years. Treatment effects were therefore interpreted separately for each year.

#### 2.6.2 Soil Hydraulic Measurements

Infiltration rates were measured using a hood infiltrometer (IL 2700, Umwelt-Geräte-Technik GmbH, Müncheberg, Germany) at a negative pressure head of -0.1 cm to characterize near-saturated water flow. Measurements were conducted before mulch application and on two subsequent dates in each year (DAM -14, 34 and 83 in 2025; DAM -40, 50 and 86 in 2026). Unsaturated hydraulic conductivity (Kᵤ) was subsequently derived from the measured steady-state infiltration rates using Wooding’s (1968) analytical solution in combination with Gardner’s (1958) exponential conductivity model.

Infiltration rates were measured in the surrounding field plots using a hood infiltrometer (IL 2700, Umwelt-Geräte-Technik GmbH, Müncheberg, Germany) at the negative pressure head of −0.1 cm to characterize near-saturated water flow. Measurements were conducted before mulch application and on two subsequent dates in each year (DAM -14, 34 and 83 in 2025; DAM -40, 50 and 86 in 2026). Unsaturated hydraulic conductivity (Kᵤ) was subsequently derived from the measured steady-state infiltration rates using Wooding’s (1968) analytical solution in combination with Gardner’s (1958) exponential conductivity model.

In addition to the soil sensors installed within the lysimeters (see section **Fehler! Verweisquelle konnte nicht gefunden werden.**), two tensiometers (Bambach Premium-GL, type LM-GL, Pronova Analysentechnik GmbH & Co. KG, Berlin, Germany) were installed at randomly selected positions in each surrounding field plot between planting rows at depths of 0.20 and 0.50 m below the soil surface. ψₘ was recorded at hourly intervals. Measurements at 0.20 m additionally served as the basis for irrigation scheduling.

Daily mean VWC and ψₘ were calculated as the arithmetic means of valid measurements for each sensor and depth separately. Daily treatment means were subsequently calculated across available replicates. Relative changes in VWC were calculated individually for each lysimeter and depth using DAM -1 as the reference:

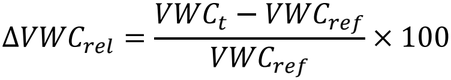

To characterize soil water availability to plants (PAW), days with daily mean ψₘ within a predefined range of -20 to -2 kPa were counted separately for each sensor, depth and experimental year. The lower threshold corresponded to the irrigation threshold established for both crops. The proportion of days within this range was calculated as:

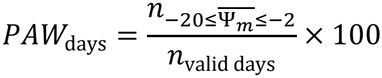

where n_valid days_ represents the total number of days with valid measurements during the respective observation period.

#### 2.6.3 Biomass and Yield Measurements

At harvest, aboveground plant biomass was assessed within 1 m^2^ from a randomly selected bed in each plot surrounding lysimeters as well as the complete lysimteter area to determine crop yield (in fresh matter, FM), dry matter (DM), and plant nitrogen uptake. Measurements from both areas were upscaled to t per hectare. Marketable and non-marketable yield fractions were separated and quantified individually. In 2025, pointed cabbage plants were harvested by cutting the stems at the base. The cabbage heads were separated from the surrounding outer leaves, which were classified as non-marketable harvest residues. In 2026, harvested leek plants were trimmed to a standardized length of 0.50 m to approximate commercial product preparation. The removed leaf portions were classified as non-marketable biomass. To determine DM, representative samples were oven-dried at 60 °C for 72 h. The dried samples were subsequently ground and homogenized for elemental analysis.

DM and nitrogen (N) concentrations were assessed to estimate total aboveground N uptake. Marketable FM was used to calculate crop yield, whereas N uptake was determined from the combined aboveground biomass fractions. Nitrogen utilization efficiency (NUtE) in lyimeters and surrounding plots was subsequently calculated as the ratio of marketable yield to total aboveground plant N uptake (kg fresh mass kg⁻¹ N).

### 2.7 Chemical Plant and Soil Analytics

Total N and carbon (C) concentrations were determined by dry combustion using an elemental analyser (Vario MAX cube, Elementar Analysensysteme GmbH, Hanau, Germany). Elemental concentrations were expressed as percentages of DM.

Aboveground N uptake was calculated from the DM and N concentration of the respective plant fractions. Total aboveground N uptake was determined by summing the N contained in marketable biomass and harvest residues. Nitrogen utilization efficiency (NUtE) was calculated as the ratio of marketable yield to total aboveground N uptake (kg FM kg⁻¹ N).

### 2.8 Water and nitrogen use efficiencies

Following the partitioning of nitrogen use efficiency (NUE) into N uptake efficiency (NUpE) and N utilization efficiency (NUtE) (*Moll* et al., 1982), we related aboveground plant N uptake (U) and marketable fresh yield (Y) to N supply (S). N quantities and yield were expressed in kg ha⁻¹.

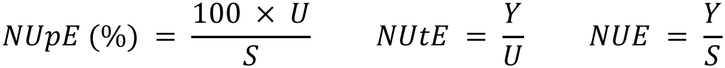

NUpE is expressed as a percentage, NUtE as kg FM per kg N taken up and NUE as kg FM per kg N supplied.

Intrinsic water use efficiency (WUE_i_) was calculated as the ratio of A to g_s_, with g_s_ expressed in mol H₂O m⁻² s⁻¹. Crop water use efficiency (WUE_c_) and crop water productivity (WP_c_) were calculated from aboveground dry mass (D) and marketable fresh yield (Y) with lysimeter data, respectively, using cumulative ET_c_ in m³ ha⁻¹.

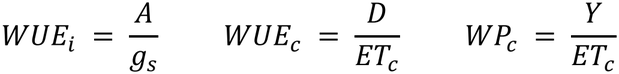

### 2.9 Data Analysis

Statistical analyses were conducted in R (R Core Team, 2026). Experimental plots were considered independent experimental units (*n* = 5 per treatment), with individual plants treated as subsamples where relevant. Data analyses were conducted separately for each year and, where applicable, by measurement location (lysimeter or surrounding field) and soil depth. Measured parameters were evaluated both over the entire growing season and separately for the three crop growth stages (initial, mid-season, and end-season), following the classification described by Ramos et al. (2024). Study-specific DAM thresholds for these stages were defined as DAM 24 and 47 in 2025 as well as DAM 34 and 68 in 2026.

Primary repeated-measures series (including daily soil moisture and microclimate measurements as well as soil hydraulic and gas exchange campaign observations) were analyzed using linear mixed-effects models estimated by restricted maximum likelihood (REML), with mulch treatment and day after mulching (DAM) as fixed effects and nested block and plot random intercepts. These models followed the general structure:

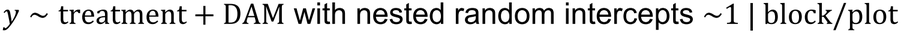

Daily series were cross-checked against continuous-time autoregressive error models and paired block-mean t-tests to flag p < 0.05 boundary sensitivity. For single measurement dates, DAM and the plot-level random intercept were omitted. Seasonal means, cumulative values, and efficiencies were compared using paired block t-tests.

Correlation between soil and air temperatures was evaluated using linear regression and Pearson correlation. Relationships between daily lysimeter ETc and year-centered volumetric water content at 0.20 m depth (DAM ≥ 0) were modelled separately for each year using linear mixed-effects models with a treatment × VWC interaction, adjusting for DAM with a random block intercept, to test for treatment differences in ETC-VWC slopes.

As a supplementary continuous-sensor analysis limited to soil moisture (VWC, ψ_m_) and soil temperature (T_soil_), observations from DAM ≥ 0 were grouped into early, mid, and late growth stages and fitted by REML

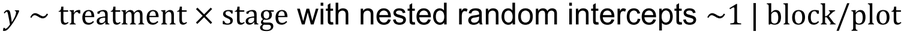

to determine changing effect dynamics within the growing seasons. Climate water balance (CWB = P − ET_0_) was summarized descriptively by stage alongside these outputs rather than modeled with treatment contrasts.

Across the study. all tests were two-sided and unadjusted at p < 0.05. In exploratory summary tables, p < 0.05 is treated as statistically significant and 0.05 ≤ p ≤ 0.10 as suggestive trends.

## 3 Results

### 3.1 Climate water balance (CWB)

The cumulative CWB was more negative during leek cultivation in 2026 than during pointed cabbage cultivation in 2025 (**Fehler! Verweisquelle konnte nicht gefunden werden.**). Rainfall was lower during the 2026 growing season, particularly in July, whereas total water input from rainfall and irrigation was greater (Figure 2). In both years, the CWB was predominantly negative during the initial stage, although individual rainfall events resulted in temporarily positive daily balances. During the mid-season stage, the climatic water deficit increased in both years. In 2025, frequent rainfall events during the end-season stage resulted in an almost balanced CWB over this period. In contrast, the water deficit progressively increased throughout the 2026 growing season, reaching its maximum during the end-season stage (Figure 1). Although irrigation compensated for the climatic water deficit, the two growing seasons differed in their climatic water conditions, with a more balanced CWB towards the end of 2025 and a progressively increasing deficit throughout 2026.

**Figure 1:**
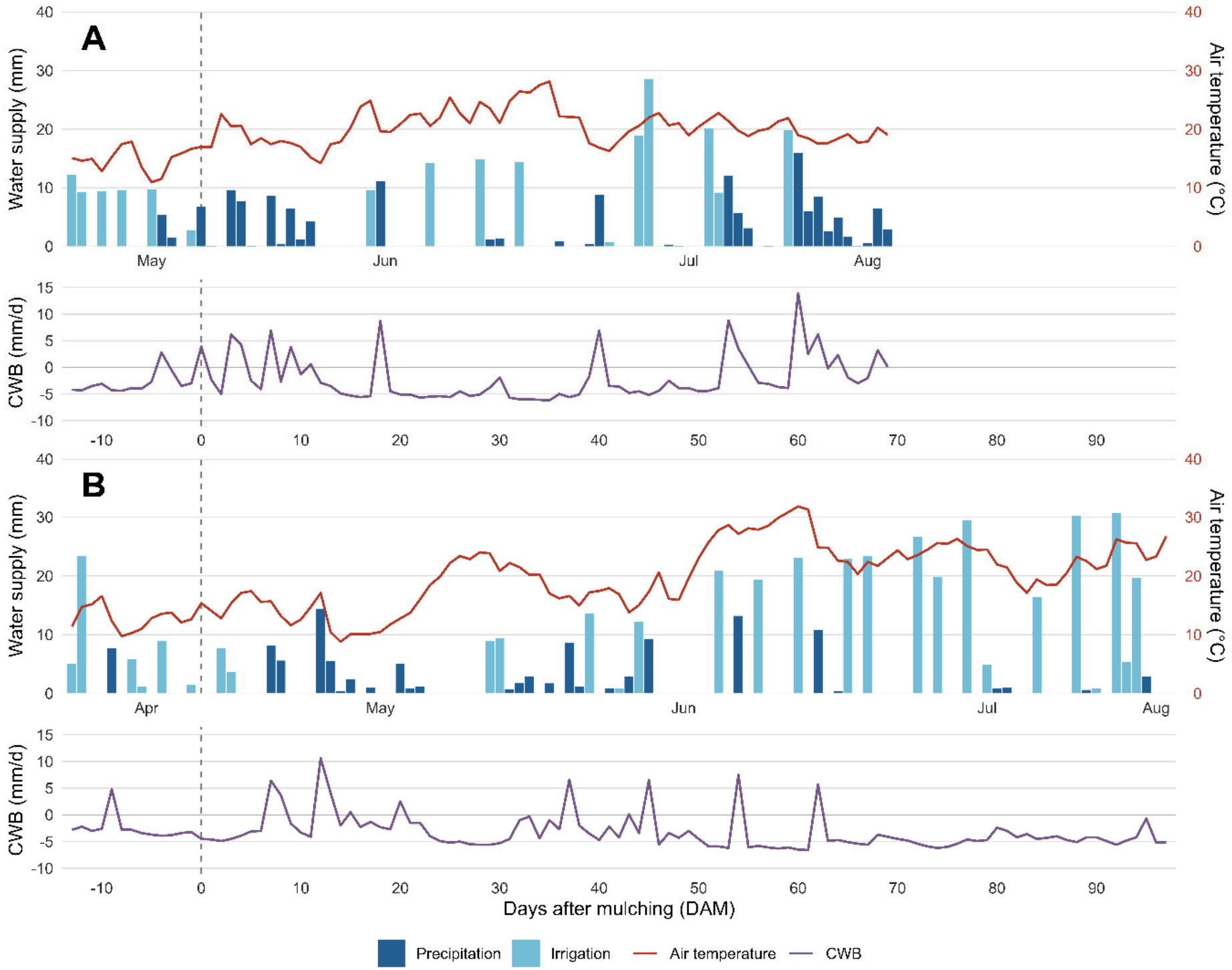
Water supply, daily mean air temperature (red), and daily climate water balance (purple) during the cultivation of pointed cabbage in 2025 (A) and leek in 2026 (B). Dark blue and light blue bars represent daily precipitation and irrigation, respectively. Vertical dashed lines indicate the date of mulch application (DAM 0).

**Figure 2:**
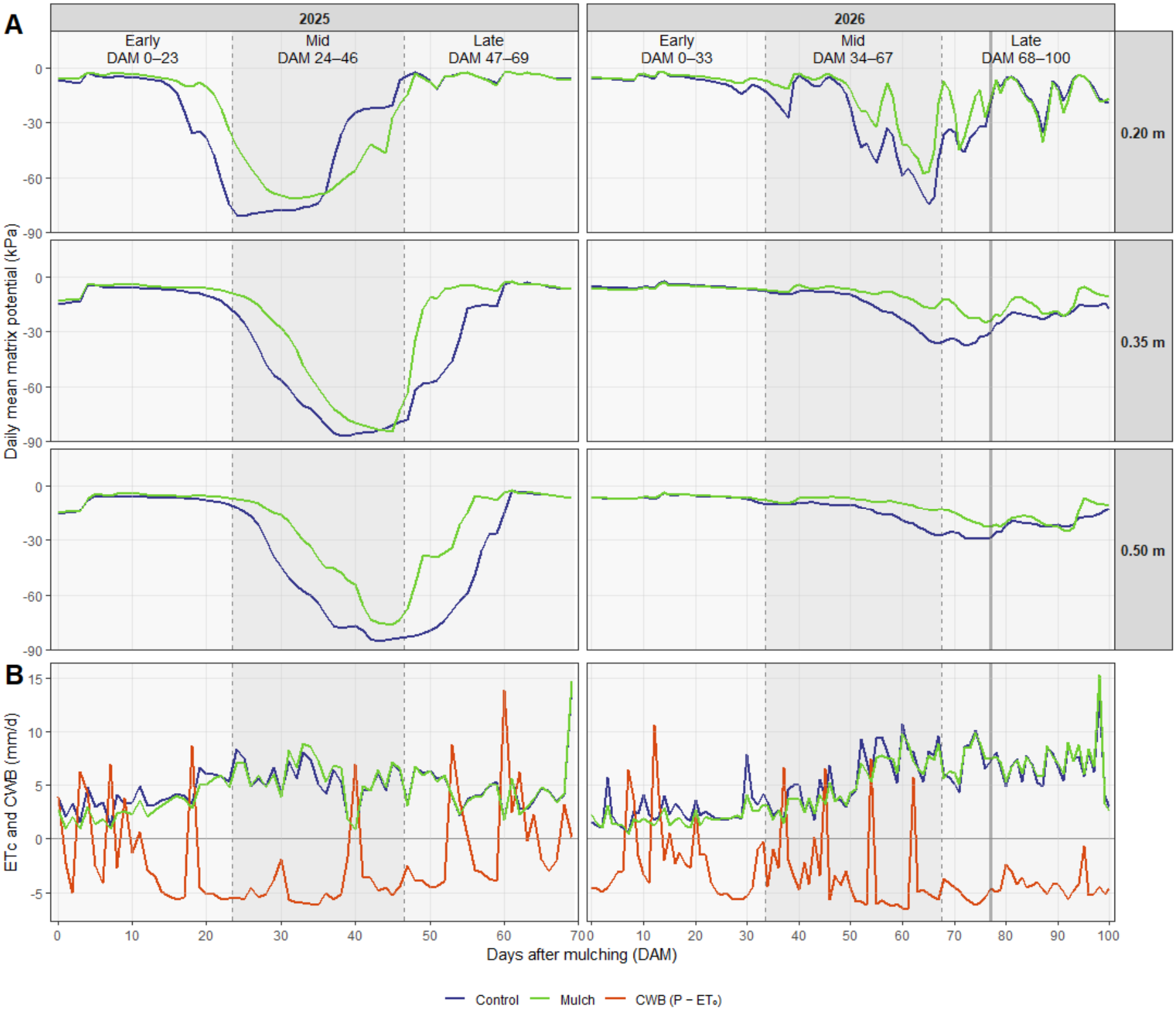
Temporal dynamics of daily mean soil matrix potential (ψ_m_, kPa) in the lysimeters at soil depths of 0.20, 0.35 and 0.50 m (A), crop evapotranspiration (ETc, mm d⁻¹) and climate water balance (CWB, mm d⁻¹, orange) (B) after transfer mulch application of pointed cabbage in 2025 and leek in 2026. Purple and green lines represent daily means of the control and mulch treatments, as measured in weighing lysimeters. Vertical dashed lines and background shading delineate the early, mid and late stages of the cultivation period. DAM indicates days after mulching. Vertical grey line at DAM 77 in 2026 is a chosen MTP for leaf gas exchange measurements.

**Figure 3:**
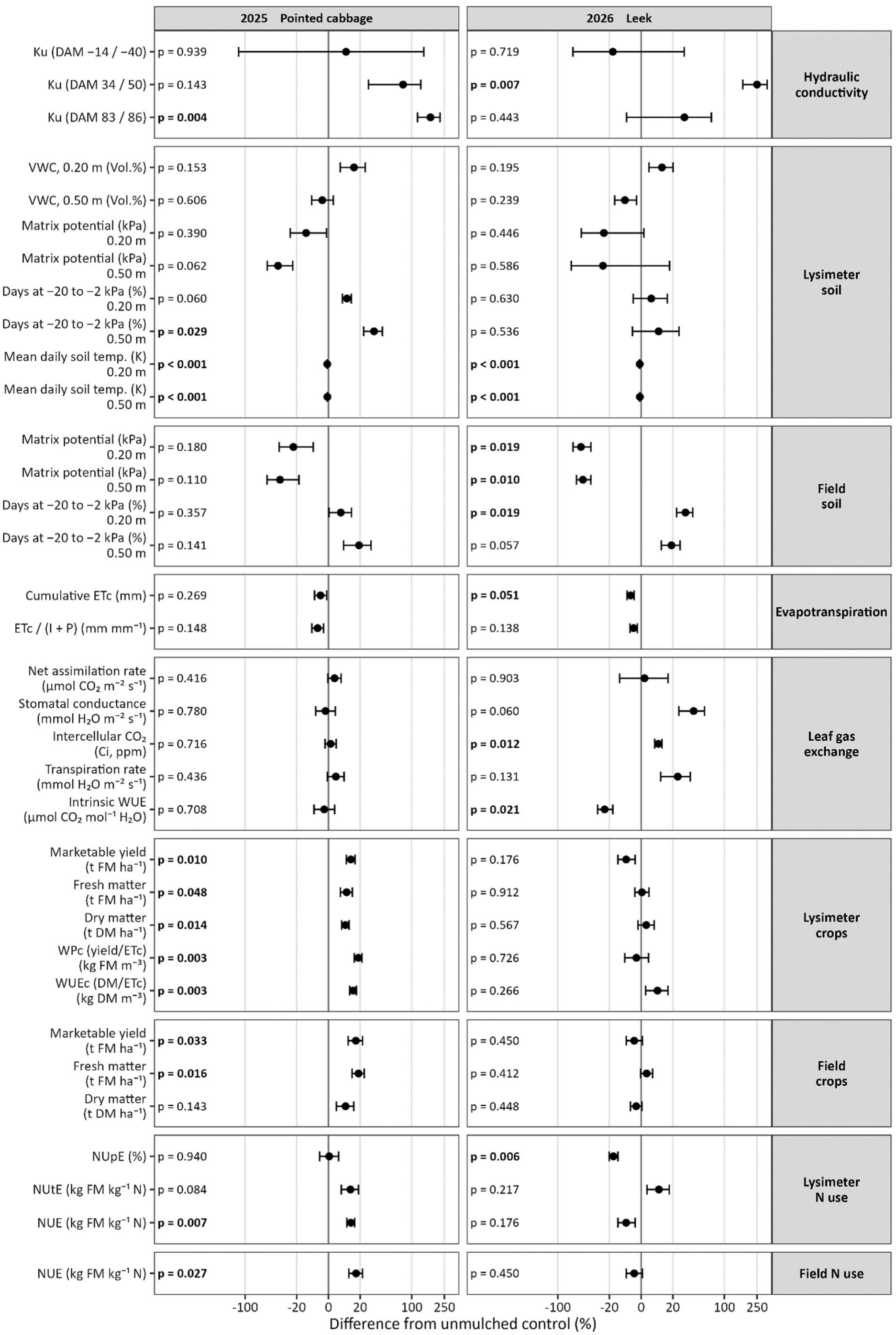
Relative differences between mulched and unmulched control. Points represent the relative difference between treatment means, with horizontal error bars indicating ±1 standard error (SE). Negative differences in matric suction indicate less negative soil matric potentials. Unsaturated hydraulic conductivity (Kᵤ) was averaged across post-mulching measurement dates.

### 3.2 Unsaturated Hydraulic conductivity (K_u_)

Unsaturated hydraulic conductivity was higher under transfer mulch in the overall analysis for both crops (**Fehler! Verweisquelle konnte nicht gefunden werden.**). In 2025, no treatment differences were observed before mulch application. However, conductivity increased under mulch between the pre-mulching and final measurements, whereas no significant temporal changes were detected in the control. Conductivity peaked at the end of the growing season (DAM 83), when it was 169.6% higher under mulch than in the control. Noteably, conductivity measured before mulch application in 2026, was numerically lower in mulched plots, although not significantly, indicating a levelling of the positive mulch effect observed in the previous year. In 2026, conductivity under mulch peaked during the mid-season (DAM 50), reaching values 249.8% higher than in the control (**Fehler! Verweisquelle konnte nicht gefunden werden.**).

### 3.3 Soil moisture

#### 3.3.1 Volumetric water content in the lysimeters

In both crops, no significant treatment effects on volumetric water content (VWC) were detected (**Fehler! Verweisquelle konnte nicht gefunden werden.**). Across the soil profile, VWC tended to be higher under mulch at 0.20 and 0.35 m but lower at 0.50 m . Relative to pre-mulch values, VWC at 0.20 m declined under both treatments, although the decrease was less pronounced under mulch in both crops. In pointed cabbage, VWC under mulch increased in the underlying soil layers, whereas values in the control remained close to baseline. In leek, VWC under mulch remained close to baseline at 0.35 and 0.50 m, while VWC in the control declined throughout the profile (**Fehler! Verweisquelle konnte nicht gefunden werden.**).

#### 3.3.2 Soil matrix potential (Ψ_m_) in the lysimeters and field

In 2025, daily mean ψ_m_ was significantly less negative under mulch than in the control at 0.35 and 0.50 m in the lysimeters and at 0.50 m in the surrounding field. Compared with the control, the magnitude of ψ_m_ under mulch was 31.1% and 38.0% lower at 0.35 and 0.50 m, respectively, in the lysimeters, and 36.5% lower at 0.50 m in the surrounding field. At 0.20 m, no significant treatment differences were observed in either setting. In 2026, daily mean ψ_m_ was significantly less negative under mulch than in the control throughout the measured soil profile in both settings. At 0.20 m, the magnitude of ψ_m_ under mulch was 29.2% lower than in the control in the lysimeters and 45.6% lower in the surrounding field. The percentage of days on which ψ_m_ remained within the defined plant-available water range (−20 to -2 kPa) was consistently higher under mulch than in the control. This difference was statistically significant in the lysimeters at 0.35 and 0.50 m in 2025 and in the surrounding field at 0.20 m in 2026. Although no significant treatment effects on VWC were detected in the lysimeters in either year, ψ_m_ was significantly less negative under mulch, particularly in the deeper soil layers in 2025 and throughout the measured profile in 2026.

Stage-resolved mixed models confirmed that the whole-season matrix potential Ψ_m_ responses were not uniform across the growing season, instead emerging predominantly during periods of stronger soil drying and drawdown (Table 3). In 2025, the lysimeter mulch effects at 0.35 and 0.50 m were anchored in the middle and late stages: at 0.50 m, ψ_m_ was less negative under mulch than in the control during both the middle and late stages, whereas at 0.35 m a significant mulch effect emerged in the late stage following a suggestive trend in the mid stage. Although whole-season contrasts at 0.20 m were non-significant in 2025, stage analysis exposed an early-season significant mulch advantage in the surrounding field plots and a suggestive trend in the lysimeters. Thus, the actual locus of measurable mulch effects on soil moisture shifted throughout the season. In 2026, the surrounding field plots showed pronounced mulch effects during the middle and late stages. In contrast to the whole-season summary and the field-plot responses, none of the stage-specific ψ_m_ contrasts in the 2026 lysimeters reached statistical significance, indicating that the apparent season-wide 2026 lysimeter effect was weaker when partitioned into discrete growth stages.

**Table 3:** Phase-specific, two-sided, unadjusted p-values from REML linear mixed-effects models for treatment contrasts (transfer mulch vs. unmulched control) in mean daily soil matric potential ψ_m_ , kPa), mean daily soil temperature (T_soil_, °C), and cumulative crop evapotranspiration ETc, mm) across the early, mid, and late cultivation phases in 2025 (pointed cabbage) and 2026 (leek) in the lysimeters and surrounding field plots. Effects of transfer mulching on soil hydraulic properties, soil water status, soil temperature, evapotranspiration, leaf gas exchange, biomass production, and water and nitrogen use efficiencies in pointed cabbage (2025) and leek (2026). Values represent treatment means for the unmulched control and transfer mulch treatments. P-values were obtained from two-sided paired t-tests. Significant differences between treatments (p < 0.05) are indicated in bold.

| Year | Location | Parameter | Unit | Early | Mid | Late |
|---|---|---|---|---|---|---|
| 2025 | Lysimeter | Mean daily ψ<sub>m</sub>, 0.20 m | kPa | 0.082 | 0.731 | 0.942 |
|  | Lysimeter | Mean daily ψ<sub>m</sub>, 0.35 m | kPa | 0.627 | 0.079 | 0.038 |
|  | Lysimeter | Mean daily ψ<sub>m</sub>, 0.50 m | kPa | 0.802 | 0.018 | 0.017 |
|  | Lysimeter | Mean daily T<sub>soil</sub>, 0.20 m | °C | < 0.001 | < 0.001 | 0.231 |
|  | Lysimeter | Mean daily T<sub>soil</sub>, 0.35 m | °C | < 0.001 | < 0.001 | 0.218 |
|  | Lysimeter | Mean daily T<sub>soil</sub>, 0.50 m | °C | < 0.001 | < 0.001 | 0.294 |
|  | Lysimeter | Cumulative ETc | mm | 0.004 | 0.352 | 0.834 |
|  | Field | Mean daily ψ<sub>m</sub>, 0.20 m | kPa | 0.015 | 0.256 | 0.823 |
|  | Field | Mean daily ψ<sub>m</sub>, 0.50 m | kPa | 0.757 | 0.022 | 0.549 |
| 2026 | Lysimeter | Mean daily ψ<sub>m</sub>, 0.20 m | kPa | 0.768 | 0.135 | 0.846 |
|  | Lysimeter | Mean daily ψ<sub>m</sub>, 0.35 m | kPa | 0.936 | 0.331 | 0.248 |
|  | Lysimeter | Mean daily ψ<sub>m</sub>, 0.50 m | kPa | 0.941 | 0.34 | 0.388 |
|  | Lysimeter | Mean daily T<sub>soil</sub>, 0.20 m | °C | < 0.001 | < 0.001 | 0.072 |
|  | Lysimeter | Mean daily T<sub>soil</sub>, 0.35 m | °C | < 0.001 | < 0.001 | 0.043 |
|  | Lysimeter | Mean daily T<sub>soil</sub>, 0.50 m | °C | < 0.001 | < 0.001 | 0.033 |
|  | Lysimeter | Cumulative ETc | mm | 0.207 | 0.044 | 0.028 |
|  | Field | Mean daily ψ<sub>m</sub>, 0.20 m | kPa | 0.454 | 0.002 | 0.078 |
|  | Field | Mean daily ψ<sub>m</sub>, 0.50 m | kPa | 0.371 | 0.008 | < 0.001 |

**Table 4:** Effects of transfer mulching on soil hydraulic properties, soil water status, soil temperature, evapotranspiration, leaf gas exchange, biomass production, and water and nitrogen use efficiencies in pointed cabbage (2025) and leek (2026). Values represent treatment means for the unmulched control and transfer mulch treatments. P-values were obtained from two-sided paired t-tests. Significant differences between treatments (p < 0.05) are indicated in bold.

| Parameter | Unit | Control | Mulch | p-value | Control | Mulch | p-value |
|---|---|---|---|---|---|---|---|
| Hydraulic conductivity |  |  |  |  |  |  |  |
| Ku (DAM −14 / −40) | cm d<sup>−1</sup> | 384.48 | 423.59 | 0.939 | 1449.44 | 1197.88 | 0.719 |
| Ku (DAM 34 / 50) | cm d<sup>−1</sup> | 981.03 | 1748.09 | 0.143 | 840.73 | 2940.81 | 0.007 |
| Ku (DAM 83 / 86) | cm d<sup>−1</sup> | 971.28 | 2618.90 | 0.004 | 1782.65 | 2323.11 | 0.443 |
| Lysimeter soil |  |  |  |  |  |  |  |
| VWC, 0.20 m | Vol.% | 19.72 | 22.76 | 0.153 | 21.84 | 24.51 | 0.195 |
| VWC, 0.50 m | Vol.% | 17.64 | 17.03 | 0.606 | 19.90 | 18.06 | 0.239 |
| Matrix potential, 0.20 m | kPa | -26.99 | -23.42 | 0.390 | -18.34 | -13.84 | 0.446 |
| Matrix potential, 0.50 m | kPa | -34.23 | -21.19 | 0.062 | -14.23 | -10.62 | 0.586 |
| Days at −20 to −2 kPa, 0.20 m | % | 61.90 | 68.57 | 0.060 | 74.92 | 79.21 | 0.630 |
| Days at −20 to −2 kPa, 0.50 m | % | 56.86 | 75.43 | 0.029 | 82.18 | 90.50 | 0.536 |
| Mean daily soil temp., 0.20 m | K | 293.29 | 291.32 | < 0.001 | 294.46 | 292.21 | < 0.001 |
| Mean daily soil temp., 0.50 m | K | 292.98 | 291.29 | < 0.001 | 293.73 | 291.68 | < 0.001 |
| Field soil |  |  |  |  |  |  |  |
| Matrix potential, 0.20 m | kPa | -23.42 | -18.10 | 0.180 | -27.59 | -13.43 | 0.019 |
| Matrix potential, 0.50 m | kPa | -28.41 | -18.25 | 0.110 | -11.61 | -6.01 | 0.010 |
| Days at −20 to −2 kPa, 0.20 m | % | 64.66 | 69.19 | 0.357 | 57.79 | 75.92 | 0.019 |
| Days at −20 to −2 kPa, 0.50 m | % | 64.08 | 76.33 | 0.141 | 84.07 | 100.00 | 0.057 |
| Evapotranspiration |  |  |  |  |  |  |  |
| Cumulative ETc | mm | 376.35 | 359.65 | 0.268 | 527.16 | 493.65 | 0.0508 |
| ETc / (I + P) | mm mm<sup>−1</sup> | 1.09 | 1.02 | 0.148 | 1.04 | 0.99 | 0.138 |
| Parameter | Unit | Control | Mulch | p-value | Control | Mulch | p-value |
| Leaf gas exchange |  |  |  |  |  |  |  |
| Net assimilation rate | µmol CO<sub>2</sub> m<sup>−2</sup> s<sup>−1</sup> | 17.01 | 17.59 | 0.416 | 9.87 | 10.06 | 0.903 |
| Stomatal conductance | mmol H<sub>2</sub>O m<sup>−2</sup> s<sup>−1</sup> | 236.78 | 232.87 | 0.780 | 175.02 | 246.26 | 0.060 |
| Intercellular CO<sub>2</sub> (Ci) | ppm | 257.17 | 260.28 | 0.716 | 287.30 | 316.08 | 0.012 |
| Transpiration rate | mmol H<sub>2</sub>O m<sup>−2</sup> s<sup>−1</sup> | 4.54 | 4.73 | 0.436 | 2.40 | 2.97 | 0.131 |
| Intrinsic WUE | µmol CO<sub>2</sub> mol<sup>−1</sup> H<sub>2</sub>O | 85.74 | 83.72 | 0.708 | 78.74 | 59.92 | 0.021 |
| Lysimeter crops |  |  |  |  |  |  |  |
| Marketable yield | t FM ha<sup>−1</sup> | 70.36 | 79.70 | 0.010 | 63.66 | 58.22 | 0.176 |
| Fresh matter | t FM ha<sup>−1</sup> | 105.30 | 116.41 | 0.048 | 85.51 | 85.90 | 0.912 |
| Dry matter | t DM ha<sup>−1</sup> | 7.98 | 8.76 | 0.014 | 10.73 | 11.03 | 0.567 |
| WPc (yield/ETc) | kg FM m<sup>−3</sup> | 18.70 | 22.17 | 0.003 | 11.73 | 11.42 | 0.726 |
| WUEc (DM/ETc) | kg DM m<sup>−3</sup> | 2.12 | 2.44 | 0.003 | 1.99 | 2.18 | 0.266 |
| Field crops |  |  |  |  |  |  |  |
| Marketable yield | t FM ha<sup>−1</sup> | 112.13 | 130.90 | 0.033 | 46.69 | 44.89 | 0.450 |
| Fresh matter | t FM ha<sup>−1</sup> | 147.21 | 174.73 | 0.016 | 73.82 | 76.12 | 0.412 |
| Dry matter | t DM ha<sup>−1</sup> | 11.69 | 12.84 | 0.143 | 7.63 | 7.42 | 0.448 |
| Lysimeter N use |  |  |  |  |  |  |  |
| NUpE | % | 66.22 | 66.50 | 0.940 | 78.03 | 64.80 | 0.006 |
| NUtE | kg FM kg<sup>−1</sup> N | 471.11 | 532.33 | 0.084 | 358.15 | 395.01 | 0.217 |
| NUE | kg FM kg<sup>−1</sup> N | 311.95 | 353.57 | 0.007 | 279.23 | 255.36 | 0.176 |
| Field N use |  |  |  |  |  |  |  |
| NUE | kg FM kg<sup>−1</sup> N | 496.89 | 580.92 | 0.027 | 204.79 | 196.89 | 0.450 |
| Climate shared by both treatments |  |  |  |  |  |  |  |
| CWB (P − ET0) | mm | -182.2 |  | — | -361.7 |  | — |

### 3.4 Soil temperature (T_soil_) in the lysimeters

Mean daily soil temperature was significantly lower under mulch at all measured depths in both years and for both crops (**Fehler! Verweisquelle konnte nicht gefunden werden.**). At a depth of 0.20 m, mulching reduced T_soil_ by 2.0 °C in pointed cabbage and 2.3 °C in leek (**Fehler! Verweisquelle konnte nicht gefunden werden.**).

Stage-resolved mixed models confirmed that mulch cooling in the lysimeters was strongest and most consistent during the early and middle stages of both years, reducing T_soil_ across all three depths (0.20, 0.35, and 0.50 m; Table 3). By the late stage, however, the two seasons diverged: in 2025, treatment differences were no longer significant at any depth, whereas in 2026 significant cooling persisted at 0.35 m and 0.50 m, with a suggestive trend at 0.20 m.

The relationship between daily mean air temperature (T_air_, cf. Figure 1) and T_soil_ differed between treatments and years. In 2025, a 1 °C increase in daily mean T_air_ was associated with an increase in T_soil_ of 0.60 °C in the control and 0.25 °C under mulch, corresponding to a 57.6% reduction in temperature response under mulch. The relationship was also weaker under mulch (R² = 0.37) than in the control (R² = 0.61). In 2026, the corresponding increase in T_soil_ was 0.66 °C in the control and 0.57 °C under mulch, representing a smaller reduction in temperature response of 14.1%. In this year, the coefficient of determination was similar between treatments (R² = 0.82).

### 3.5 Crop evapotranspiration (ET_c_) in the lysimeters

Seasonal ET_c_ was numerically lower under mulch in both crops, although a significant treatment effect was detected only in the 2026 season (**Fehler! Verweisquelle konnte nicht gefunden werden.**).

Stage-resolved lysimeter summaries showed that the mulch effect shifted across cultivation phases and differed between crops: in 2025 (pointed cabbage), mulch significantly reduced ETc during the early phase (Table 3), whereas differences were non-significant in the middle and late phases. In 2026 (leek), the early-phase reduction was non-significant, followed by a significant reduction in the middle phase and a significant increase in the late phase.

In pointed cabbage, daily ETc decreased more steeply with increasing shallow soil water content under mulch than in the control (Figure 2), whereas the difference between treatment slopes was not statistically significant in leek. Overall, mulch suppression of ETc was strongest early in pointed cabbage and mid-season in leek, reversing to a modest late-season increase in leek under unadjusted tests.

In pointed cabbage, daily ET_c_ decreased more steeply with increasing shallow soil water content under mulch than in the control (Figure 2), whereas the difference between treatment slopes was not statistically significant in leek.

In the separate cultivation-phase analysis, ETc under mulch was 22.3% lower than in the control during the early phase in pointed cabbage and 17.6% lower in leek in 2026. However, the treatment difference was statistically significant only in pointed cabbage. During the mid phase, the direction of the treatment response differed between crops, with ETc being 6.1% higher under mulch in pointed cabbage but 7.7% lower in leek in 2026. In the late phase, treatment differences were small (1.0% and 4.5% higher under mulch in pointed cabbage and leek, respectively) and no longer significant after adjustment for multiple comparisons. Overall, the treatment effect on ETc was most pronounced during the early phase and diminished towards the end of the growing season, with contrasting responses between crops during the mid phase.

### 3.6 Crop performance

#### 3.6.1 Leaf gas exchange in the field

In 2025, net CO₂ assimilation rate, stomatal conductance, intercellular CO₂ concentration and transpiration rate did not differ significantly between treatments across measurement dates (**Fehler! Verweisquelle konnte nicht gefunden werden.**). In 2026, gₛ, T and Cᵢ were numerically higher under mulch, while A remained similar between treatments.

During the mid-season campaigns (DAM 56 and 64), field ψ_m_was less negative under mulch at both depths (Figure 2). No significant treatment differences in A, gₛ or T were detected during these campaigns. However, Cᵢ was 40.4% higher under mulch on DAM 64 (**Fehler! Verweisquelle konnte nicht gefunden werden.**).

The largest treatment differences in leaf gas exchange occurred during the late measurement campaign (DAM 77), when gₛ, T and Cᵢ were significantly higher under mulch than in the control by 165.8%, 95.1% and 13.8%, respectively (**Fehler! Verweisquelle konnte nicht gefunden werden.**). These differences coincided with less negative field ψₘ at 0.50 m under mulch than in the control (−7.1 vs. -26.7 kPa; Figure 2), while no significant treatment difference was observed at 0.20 m. Measurements were conducted under high atmospheric temperatures (maximum daily Tₐᵢᵣ: 33.4 °C) and a negative daily climate water balance (CWB: -4.6 mm; Figure 1).

#### 3.6.2 Biomass and marketable yield

In 2025, marketable yield and total fresh matter of pointed cabbage were higher under mulch than under the control treatment in both the lysimeter and field plots (**Fehler! Verweisquelle konnte nicht gefunden werden.**). Dry matter was significantly higher under mulch in the lysimeter plots, whereas no significant treatment difference was observed in the surrounding field (**Fehler! Verweisquelle konnte nicht gefunden werden.**). In 2026, marketable yield, fresh matter and dry matter of leek did not differ significantly between treatments in either setting. Absolute biomass and yield values differed between the lysimeter and field crops in both years. In 2025, all three parameters were lower in the lysimeter crops than in the surrounding field, irrespective of treatment. In contrast, in 2026, marketable yield and fresh matter were higher in the lysimeter crops, whereas dry matter was higher in the surrounding field. These differences coincided with contrasting harvest dates: pointed cabbage in the lysimeter plots was harvested 9 days later than in the surrounding field in 2025, whereas leek in the lysimeter plots was harvested 20 days earlier in 2026. Thus, differences in harvest timing may have contributed to the observed differences in biomass accumulation and yield between the two settings.

#### 3.6.3 Water use efficiency and crop water productivity

In 2025, intrinsic water use efficiency did not differ significantly between treatments (**Fehler! Verweisquelle konnte nicht gefunden werden.**). In 2026, WUEᵢ was significantly lower under mulch by 23.9% (**Fehler! Verweisquelle konnte nicht gefunden werden.**). The largest reductions were observed during the measurement campaigns at DAM 64 and DAM 77, amounting to 50.8% and 44.6%, respectively. This lower WUEᵢ under mulch coincided with the higher stomatal conductance observed during the late measurement campaign (DAM 77; see Section 1.6.1).

Crop water productivity was significantly higher under mulch in 2025, increasing by 18.6% in the lysimeters and 22.7% in the field (**Fehler! Verweisquelle konnte nicht gefunden werden.**). In 2026, no significant treatment differences in WPc were detected in either the lysimeters or the field. The treatment-related differences in WPc corresponded with the observed differences in marketable yield between treatments, particularly in 2025.

Biomass-based crop water use efficiency was numerically higher under mulch in both years and at both harvest locations (**Fehler! Verweisquelle konnte nicht gefunden werden.**). Treatment differences were significant in the lysimeters in 2025 (+14.8%) and in the field in 2026 (+6.3%) (**Fehler! Verweisquelle konnte nicht gefunden werden.**).

#### 3.6.4 Nitrogen use efficiency

Agronomic nitrogen use efficiency was significantly higher under mulch in 2025 (**Fehler! Verweisquelle konnte nicht gefunden werden.**), increasing by 13.3% in the lysimeters and 16.9% in the field (**Fehler! Verweisquelle konnte nicht gefunden werden.**). In 2026, no significant treatment differences in NUE were detected in either the lysimeters or the field.

In the lysimeters, shoot N uptake and nitrogen uptake efficiency (NUpE) were significantly lower under mulch in 2026, whereas nitrogen utilization efficiency (NUtE) did not differ significantly between treatments. The lower NUpE under mulch was not accompanied by significant treatment effects on biomass or marketable yield. In the field, neither NUpE nor NUtE differed significantly between treatments in either year (**Fehler! Verweisquelle konnte nicht gefunden werden.**, **Fehler! Verweisquelle konnte nicht gefunden werden.**).

## 4 Discussion

The application of transfer mulch in a conventional vegetable cropping system revealed complex interactions within the soil-plant-atmosphere continuum. Combining high-resolution lysimeter measurements with soil physical, hydraulic, plant physiological and agronomic parameters provided insights into the effects of transfer mulching on soil water dynamics and crop performance. The two experimental years involved different mulch materials (grass-clover in 2025 and rye-vetch in 2026), applied under different crop and environmental conditions. However, as crop species, mulch layer thickness, nitrogen fertilization and climatic conditions also differed between years, the individual effects of mulch material cannot be separated from these factors. The following discussion therefore focuses on the observed interactions between soil properties, water fluxes, nutrient availability and crop responses.

### 4.1 Transfer mulch effects on soil hydraulic properties and plant-available water

Water supplied through precipitation and irrigation infiltrated faster and in greater quantities into the mulched topsoil during cultivation. The increase in unsaturated hydraulic conductivity observed under mulch over the course of both growing seasons suggests changes in soil pore characteristics. The higher hydraulic conductivity at a pressure head close to saturation indicates a greater contribution of large, well-connected pores to near-saturated water flow. Under transfer mulch, this may reflect the development or preservation of a more continuous and stable coarse-pore network near the soil surface. Because water flow under these conditions is highly sensitive to the connectivity of larger pores, even a relatively small increase in effective macroporosity can lead to a disproportionate increase in hydraulic conductivity (Jiang et al., 2021; Nimmo and Voss, 2023). The organic mulch layer may have contributed to these changes by modifying the hydraulic properties of the soil surface. Moret-Fernández et al. (2015) highlighted the relevance of surface cover for soil surface hydraulic behaviour, while increased saturated hydraulic conductivity has been associated with greater macro- and mesoporosity under straw mulch (*Blanco-Canqui* and *Lal*, 2007; *Kahlon* et al., 2013).

Although these studies primarily reflect longer-term effects, our findings indicate that changes in soil hydraulic properties can already occur during the first growing season following transfer mulch application. However, this effect did not persist after mulch incorporation into the soil following harvest but was restored by subsequent mulch application. Similarly, Bozzolo et al. (2025) reported higher infiltration rates under organic buckwheat/pea mixture mulch than under plastic mulch over two growing seasons.

Improved water transport through the topsoil may also increase evaporative water losses, as indicated by Körner et al. (2026) for incorporated compost. Enhanced unsaturated hydraulic conductivity can maintain water supply to the evaporation front for longer, thereby sustaining evaporation under atmospheric demand (Feifel et al., 2024). However, the extent to which this mechanism translates into actual evaporative water losses depends on the hydraulic properties and configuration of the soil surface layer. Theoretical modelling of layered soil profiles has shown that evaporation can respond non-linearly to the hydraulic contrast between the surface layer and the underlying soil. Conversely, organic mulch can act as a diffusion barrier, limiting evaporative losses (Rashidovich et al., 2019). In our study, differences between mulch types were sharpest just beneath the mulch (0-0.20 m), where lower ψ_m_ values in 2025 pointed to potentially higher evaporation under grass-clover despite lower evaporative demand, while deeper layers (0.35-0.50 m) generally retained more water than the unmulched control.

Throughout both trial years, the share of days within the plant-available range (−2 to - 20 kPa) across 0.20–0.50 m was higher under mulch than under the unmulched control, consistent with lower irrigation demand during dry spells (Hunt et al., 2010). Average ψ_m_ was less negative in 2026 (rye-vetch) than in 2025 (grass-clover) despite a stronger CWB, though year-to-year differences cannot be attributed to mulch material alone. Broadly, greater moisture retention under mulching aligns with reports for rye, living, and cut-grass mulches (Dix et al., 2024; Hefner et al., 2026; Webber et al., 2022).

More specifically, however, phase-specific contrasts indicate that mulch effects on matric potential ψ_m_ were neither uniform across depths nor synchronized between lysimeters and the surrounding field, emerging in specific windows rather than as a constant season-long shift. This distinction reflects what the two metrics measure: VWC tracks stored water volume, whereas ψ_m_ reflects its energy state through a nonlinear, hysteretic relationship (Novák and Hlaváčiková, 2019; Rasoulzadeh et al., 2025; Zeitoun et al., 2021). Thus, although our results were consistent with previous studies reporting increased soil water content under organic mulches (Vanella et al., 2025; Ye et al., 2024), the specific timing of mulch effects and their time-specific impact on matrix potential in the rooted layer matters more for downstream consequences in irrigation and soil management than seasonal averages of soil moisture alone.

### 4.2 Balancing transpiration, crop evapotranspiration and soil temperature through transfer mulching

Under midday conditions, typically characterized by peak evaporative demand, stomatal conductance and, to a lesser extent, transpiration were higher under mulch in our study in 2026. This response is noteworthy in the context of studies reporting elevated near-ground vapor pressure deficit under mulched conditions (Hnilička et al., 2013; Jiang et al., 2024; Qin et al., 2025; Qin et al., 2024; Wang et al., 2018). Qin et al. (2025) observed higher near-ground VPD with both plastic and organic mulch than for unmulched soil. Similarly, Wang et al. (2018) attributed elevated VPD above straw mulch to increased sensible heat fluxes and air temperature, accompanied by increased crop transpiration. However, mulch effects on the near-ground thermal environment are not uniform. Qin et al. (2025) reported a stronger reduction in near-ground air temperature above straw mulch than above plastic film, attributed to altered turbulent heat exchange. These findings highlight the dependence of mulch-induced microclimatic effects on mulch type and heat exchange processes.

In our study, the higher stomatal conductance and tendency towards increased transpiration in mulched leek plants coincided with higher soil moisture and lower soil temperatures. Improved soil water availability and changes in the soil microclimate may therefore have allowed plants to maintain stomatal opening despite high atmospheric evaporative demand, which was substantially greater in 2026 than in 2025, as indicated by a nearly twofold more negative climatic water balance. Similar increases in gs have been reported for maize under straw and plastic mulch (Qin et al., 2025) and for winter wheat under straw and plastic mulch (Qin et al., 2024), while increased T has been observed in cucumber under straw mulch (Hnilička et al., 2013) and maize under plastic mulch (Jiang et al., 2024). The potential importance of soil temperature is also supported by Dix et al. (2024), who associated increased cabbage productivity under rye mulch with more balanced soil temperatures. Conversely, control plants, which frequently experienced more negative ψm in the rooted soil profile, showed restricted gas exchange. This contrast was particularly pronounced at DAM 77 in 2026, when strongly negative CWB coincided with a significant decline in ψ_m_ in the control below the plant-available water threshold. These observations suggest that differences in soil water availability, potentially in combination with changes in soil temperature, contributed to the contrasting stomatal responses between mulched and unmulched plants.

Despite higher stomatal conductance, net CO_2_ assimilation rate remained unchanged under mulch, while intercellular CO_2_ concentration increased. This suggests a biochemical limitation of A rather than restricted stomatal CO_2_ supply, potentially reflecting N-induced biochemical (Rubisco) limitation of A (Perdomo et al., 2017). In 2026, reduced mineral N fertilization (−30%) and lower total shoot N uptake may have further constrained photosynthetic capacity, as discussed below.

To our knowledge, the effects of organic mulching on measured ETc have not yet been specifically investigated in leek (*Allium ampeloprasum var. porrum* L.) or cabbage (*Brassica oleracea* var. *capitata* L.). Evidence from onion (*Allium cepa* L.) suggests a potentially similar, although not statistically significant, response: Igbadun and Oinganji (2012) reported slightly lower crop coefficients under rice mulch than under unmulched conditions during early crop development (Kc = 0.50 and 0.59, respectively). More broadly, a review covering 58 agricultural and horticultural crops by Ramos et al. (2024) highlighted that mulching effects on Kc, and thus ETc, are particularly pronounced during early crop development, when canopy cover is still limited and a large proportion of the soil surface remains exposed. The review also indicated that plastic films generally reduce Kc more effectively than organic mulches, while straw mulch can reduce Kc and consequently ETc by 22% on average. However, the applicability of these findings to transfer mulching should be considered in the context of climate-dependent microclimatic responses. Mulch-induced changes in near-ground VPD, air temperature and associated heat exchange processes can vary depending on mulch type and environmental conditions. Furthermore, transfer mulch systems were not specifically considered in the review, limiting the direct applicability of these findings to our study.

The seasonal ETc response to transfer mulching differed between periods of the growing season, reflecting both climatic conditions and crop phenological development, as well as between experimental years. During early crop development, ETc was reduced by 22% in pointed cabbage (2025) and 17% in leek (2026), with the strongest mulching effect observed during this period. This is consistent with the greater potential of mulching to reduce soil evaporation when crop cover is still limited (Ramos et al., 2024). However, our results suggest that the seasonal decline in the mulching effect on ETc cannot be explained solely by increasing soil coverage as the crop develops. During the middle period, the reduction in ETc under mulch remained pronounced despite further crop development, coinciding with high atmospheric evaporative demand and a stronger decrease in ψ_m_. This suggests that, under conditions of high evaporative demand, the direct effect of mulch in suppressing soil evaporation can outweigh the effect of crop canopy coverage. This is particularly evident in leek, where soil coverage remained relatively low. Towards the end of the growing season, the mulching effect became less pronounced. Because atmospheric evaporative demand decreased only slightly, as indicated by a slightly less negative CWB, gradual decomposition and thinning of the mulch layer likely also reduced its capacity to suppress soil evaporation over time, potentially differing from the predominantly straw-based mulches (Ramos et al., 2024). In addition, soil-drying dynamics may contribute: in a 60-day laboratory column drying experiment with miscanthus residues, Carvalho et al. (2024) found that mulch reduced soil evaporation most strongly during the first 15 days of drying, whereas cumulative evaporation differences narrowed over longer drying periods and were small by day 60. Thus, the attenuation of the mulch effect on ET_c_ over time likely reflects a combination of canopy development, mulch degradation, and evolving soil moisture and drying regimes rather than any single mechanism alone.

The progressive degradation of the organic mulch layer may have further contributed to changes in its effectiveness over the growing season. The cutting date and composition of the applied mulch materials suggest differences in their maturity and decomposition potential. The grass-clover biomass applied in 2025 was relatively mature, whereas the rye-vetch biomass applied in 2026 represented a more intermediate maturity stage. Under temperate climatic conditions, rye-vetch residues may decompose relatively rapidly, particularly during the initial stages of decomposition. This has been attributed to their comparatively high contents of soluble carbon fractions and nitrogen, which can promote microbial decomposition, whereas higher lignin and neutral detergent fibre contents may slow down the breakdown of mature grass-clover residues mulch (Sievers and Cook, 2018; Singh et al., 2020; Thapa et al., 2023). These differences in residue characteristics may have influenced the persistence of the mulch layer and its capacity to restrict soil evaporation and regulate heat and water vapor exchange at the soil surface. However, their individual contributions cannot be distinguished from the effects of the different experimental conditions in 2025 and 2026.

The contrasting responses of leaf-level transpiration and seasonal ETc further highlight the importance of considering the partitioning of water losses under transfer mulching. Although T tended to increase at the leaf level, seasonal ETc at crop level tended to be lower under mulch, although this difference was not statistically significant in 2025. This pattern may be consistent with a shift in the relative contributions of soil evaporation and plant transpiration to total ETc, likely reflecting reduced soil evaporation under mulch. The physical barrier provided by the mulch layer, which restricts heat and water vapor exchange between the soil surface and the atmosphere (Wang et al., 2018), may have contributed to this reduction in soil evaporation. In our study, lower average soil temperatures and a dampened soil temperature response to increasing air temperatures may have further contributed to reduced ETc. Shifts in evaporation-transpiration partitioning in similar contexts have been reported under straw mulch, which reduced soil evaporation while increasing crop transpiration, without changing seasonal ET under adequate drip irrigation (Wang et al., 2018). In rainfed maize, plastic mulch likewise reduced soil evaporation while increasing crop transpiration (Jiang et al., 2024). Overall, these findings suggest that transfer mulching can alter the partitioning of evapotranspiration and reduce total water losses, potentially improving crop water availability.

### 4.3 Implications of transfer mulching for water- and nitrogen-use efficiency and crop productivity

Leaf gas exchange in mulched leek plants indicated that stomatal conductance remained relatively high even during periods of atmospheric drought, as indicated by strongly negative CWB_c_. However, the higher stomatal conductance did not translate into increased net CO_2_ assimilation rates or higher intrinsic water-use efficiency. Furthermore, instantaneous leaf-level A was not correlated with harvest biomass across crops or treatments. These findings suggest that the yield responses to transfer mulching cannot be explained by short-term differences in leaf-level photosynthetic performance alone. Rather, they may reflect cumulative effects of the growing conditions on crop growth and resource availability over the season. Field-scale dry matter yield responded positively to mulching in 2025, whereas no significant difference between mulched and unmulched treatments was observed in 2026.

The relevance of improved soil water availability for crop productivity also depends on the species-specific sensitivity to water stress and the underlying yield response mechanisms. Cabbage is classified as intermediately susceptible to water stress, with yield reductions occurring even under moderate irrigation deficits (Xu and Leskovar, 2014). Water deficit reduced marketable yield, even at 75% of ETc, while head DM remained unaffected. This suggests that yield losses were primarily attributable to reduced tissue water content rather than lower dry matter accumulation (Xu and Leskovar, 2014). This distinction is relevant to our 2025 results, where the positive biomass response to transfer mulching was more pronounced for fresh matter than for dry matter. Improved soil water availability may therefore have contributed to maintaining crop hydration and fresh biomass accumulation, although other mulch effects cannot be excluded.

Leek, in contrast, is considered drought-sensitive, with yield losses exceeding the proportional reduction in water supply (Kiremit and Arslan, 2018; Jezdinský et al., 2013). Reduced irrigation decreased overall plant growth and biomass accumulation, particularly plant size, leaf area and fresh and dry matter production, while leaf number and chlorophyll content remained largely unaffected (Kiremit and Arslan, 2018). Similarly, field trials confirmed the adverse effects of drought on unirrigated leek, which experienced a greater evapotranspiration deficit than drip-irrigated plants (Waverijn et al., 2024). Under controlled drought conditions, Jezdinský et al. (2013) observed reduced photosynthetic activity and approximately halved transpiration in leek, accompanied by a substantial reduction in total fresh weight.

Against this background, the higher soil water availability and lower seasonal change in VWC observed under transfer mulch may have been particularly relevant for maintaining favorable crop water conditions in leek in 2026. The maintenance of stomatal conductance under mulch, even during periods of atmospheric drought, is consistent with this interpretation. Nevertheless, the absence of a significant biomass response indicates that improved soil water availability alone was not sufficient to increase final crop yield under the prevailing experimental conditions. In addition, the higher stomatal conductance did not translate into increased leaf-level CO_2_ assimilation, suggesting that factors other than water availability may have constrained biomass accumulation. The different drought sensitivities of cabbage and leek provide a useful context for interpreting the crop responses, although the effects of crop species cannot be separated from those of experimental year and mulch material.

The contrasting biomass responses between the two experimental years may partly be related to differences in the chemical composition of the applied transfer mulch materials (Table 1). The grass-clover biomass applied in 2025 had a lower nitrogen concentration (1.45%) and a wider C:N ratio (29.18) than the rye-vetch biomass used in 2026 (2.29% N; C:N ratio of 19.67), while total carbon and organic matter contents were relatively similar. The narrower C:N ratio of rye-vetch suggests a greater potential for net nitrogen mineralization, whereas the wider ratio of grass-clover may have favoured slower nitrogen release or temporary immobilization. This is broadly consistent with findings by Bilenky et al. (2022) and Gomes et al. (2026), who highlighted the influence of residue C:N ratio on nitrogen release during decomposition. However, nitrogen dynamics also depend on residue characteristics and environmental conditions, particularly soil temperature and moisture. The relevance of residue composition for subsequent crop productivity is also supported by Hayden et al. (2023), who reported increasing yields with increasing vetch proportions in rye-vetch mixtures. This suggests that the legume proportion of cover crop residues can influence subsequent crop performance, potentially through differences in nitrogen supply. In addition, the study reported that plastic mulch helped preserve soil nitrogen, indicating that mulching may affect crop nitrogen availability not only through nutrient inputs from decomposing residues but also through changes in soil nitrogen retention.

Despite the higher nitrogen concentration of the rye-vetch biomass, this did not translate into a significant increase in fresh or dry matter yield in 2026. Conversely, in 2025, grass-clover mulch significantly increased fresh biomass yield, while dry matter yield showed a positive trend, despite the lower nitrogen concentration of this mulch material. This contrast indicates that yield responses cannot be explained by the nitrogen concentration of the mulch biomass alone, but likely reflect the combined effects of residue characteristics, mineral nitrogen availability and the physical effects of mulch cover.

In 2026, mineral N fertilization was reduced by an amount equivalent to 30% of the total nitrogen supplied by the mulch, yet yields under mulch did not differ significantly from those of the unmulched control. However, this does not establish that mulch-derived nitrogen directly substituted for mineral fertilizer. In a field study with cabbage and leek, Lynge et al. (2023) found that surface application of plant-based fertilizers, though not the same mulch materials used in this study, resulted in 26% lower N uptake and 52% lower apparent N recovery in leek, accompanied by low topsoil mineral N as well as reduced and delayed N release. Thus, delayed or limited N release from surface-applied residues, alongside decomposition conditions at the soil surface, residue traits, and year-specific weather, may help explain why N uptake did not increase accordingly. The importance of environmental conditions for translating cover crop effects into subsequent vegetable yield responses has also been demonstrated Bilenky et al. (2022).

Hefner et al. (2026) reported higher soil moisture under rye mulch than under bare soil and clover living mulch. However, under high nitrogen availability, yields under rye mulch were comparable to those under bare soil, while clover living mulch reduced yields considerably. Thus, improved soil water availability did not necessarily increase yields but may help maintain crop productivity where competition for water and nutrients occurs. This is relevant to our findings, as the effects of transfer mulching on crop productivity also differed between the two experimental years.

The nitrogen-use efficiency results provide further insight into these responses. In 2026, nitrogen uptake efficiency (NupE) was lower in the mulched lysimeter plots than in the unmulched control (64.80% and 78.03%, respectively), accompanied by lower total shoot N uptake. This indicates that the more favorable soil water conditions observed under mulch did not translate into increased nitrogen acquisition. One possible explanation is the reduced mineral N fertilization in the mulched treatment, which may not have been fully compensated by nitrogen mineralization from the surface-applied mulch. In particular, the timing of nitrogen release during mulch decomposition may not have coincided with crop nitrogen demand, potentially limiting N availability during critical growth stages. Although higher soil moisture can facilitate nitrogen transport towards roots through mass flow and diffusion, this potential benefit may have been outweighed by insufficient or delayed nitrogen supply. In contrast, agronomic nitrogen-use efficiency, expressed as fresh matter produced per unit of nitrogen supplied, was higher under mulch in 2025 in both the lysimeter and field experiments, corresponding with the more pronounced fresh biomass response observed in that year. Taken together, these results indicate that the effects of transfer mulching on nitrogen-use efficiency depended on the experimental conditions and the efficiency component considered, with no consistent improvement in nitrogen acquisition across years.

Despite contrasting effects on biomass production, transfer mulching significantly increased crop water-use efficiency (WUE_c_), calculated as fresh or dry matter production per unit of ETc, in both experimental years. This consistent response across both years may partly be attributed to reduced soil evaporation through physical soil coverage, in line with the findings of Ramos et al. (2024). The higher WUEc (DM/ETc) observed in mulched leek in the 2026 lysimeter experiment supports this interpretation. As dry matter yield did not differ significantly between treatments, the higher WUEc was primarily associated with lower ETc rather than increased biomass production. However, since ETc comprises both soil evaporation and crop transpiration, their respective contributions cannot be determined from WUEc alone. Importantly, the increase in biomass-based WUE_c_ did not consistently translate into higher marketable crop water productivity (WP_c_). While WP_c_ (marketable yield/ETc) increased under mulch in 2025, no significant improvement was observed in 2026. In 2025, lower ETc coincided with increased marketable yield, whereas in 2026 the reduction in ETc was not accompanied by a significant yield increase. Thus, improved biomass-based water-use efficiency does not necessarily result in greater marketable yield per unit of water consumed.

The effects of transfer mulching on soil water relations appear to extend beyond the reduction of evaporative water losses. The higher unsaturated hydraulic conductivity near saturation, together with the smaller seasonal changes in volumetric water content and the less negative soil matrix potentials, suggests that transfer mulching modified both water transport and the temporal dynamics of soil water availability. At the same time, the lower seasonal ETc observed under mulch, despite higher transpiration rates at the leaf level, suggests that reduced soil evaporation may have made a substantial contribution to the overall water balance. The extent to which these effects were maintained over the growing season may have depended on residue characteristics and the persistence of the mulch layer, as suggested by the differences in soil water conditions between the two mulch treatments. However, improved soil water availability alone did not consistently translate into higher crop biomass or marketable yield, indicating that the agronomic relevance of these changes also depended on nutrient availability and crop-specific responses. Thus, the effects of transfer mulching appear to depend on the interaction between residue characteristics, nutrient availability, soil water conservation and crop response, rather than on the potential nitrogen contribution of the mulch alone.

## 5 Conclusion

This study demonstrates that transfer mulching can improve soil water conditions in conventional vegetable cropping systems by modifying soil hydraulic properties, reducing seasonal changes in soil water content and lowering crop evapotranspiration. Despite a tendency towards higher crop transpiration under mulch, biomass-based crop water-use efficiency increased in both experimental years. However, this did not consistently translate into higher biomass production or marketable yield, indicating that improved soil water availability alone is not sufficient to enhance crop productivity. The agronomic effects of transfer mulching also depend on residue characteristics, nutrient availability and crop-specific responses. Differences between grass-clover and rye-vetch mulch further highlight the importance of mulch material in determining soil water dynamics and crop responses. By improving soil water conservation and crop water-use efficiency, appropriately selected transfer mulch materials may contribute to the sustainability and resilience of vegetable production systems under increasingly variable climatic conditions and growing risks of water scarcity.

## CRediT authorship contribution statement

**Lennart George**: investigation, data curation, formal analysis, visualization, writing – original draft, review and editing.

**Matthew Suomi**: investigation, writing – review and editing

**Christoph-Martin Geilfus**: writing – original draft, review and editing.

**Jana Zinkernagel**: conceptualization, supervision, funding acquisition, writing – original draft, review and editing.

## Declaration of Competing Interest

The authors declare that they have no known competing financial interests or personal relationships that could have appeared to influence the work reported in this paper.

## Acknowledgements

The authors thank Norbert Mayer for his support in the technical support in the operation and maintenance of the lysimeter facility, the laboratory team of the Department of Soil Science and Plant Nutrition for conducting the soil analyses, and the gardeners of the Department of Vegetable Crops for their care and maintenance of the experimental field.

## Funding

This work was supported by the Interreg North-West Europe Programme through the project NWE0400527, Enhancing Hydromanagement & Soil Health in Agriculture for a Climate-Wise Environment (HydroSoilWise).

## Data Availability

Data will be made available on request.

## Notes

### Competing Interest Statement

The authors have declared no competing interest.

## References

1. Allen, R.G., Pereira, L.S., Raes, D., Smith, M., 1998. Crop evapotranspiration: Guidelines for computing crop water requirements. Food and Agriculture Organization of the United States, Rome, 300 pp.

2. Baumgärtel, G., Früchtenicht, K., Hege, U., Heyn, J., Orlovius, K., 1999. Kalium-Düngung nach Bodenuntersuchung und Pflanzenbedarf – Richtwerte für die Gehaltsklasse C. VDLUFA-Standpunkt. Verband Deutscher Landwirtschaftlicher Untersuchungs- und Forschungsanstalten (VDLUFA), Darmstadt. https://www.vdlufa.de/fachinformationen-35/standpunkte-des-vdlufa/.

3. Bilenky, M.T., Nair, A., McDaniel, M.D., 2022. Effect of summer cover crops on cabbage yield, weed suppression, and N mineralization in a low input cropping system. Front. Sustain. Food Syst. 6, 1021639. 10.3389/fsufs.2022.1021639.

4. Biswas, T., Bandyopadhyay, P.K., Nandi, R., Mukherjee, S., Kundu, A., Reddy, P., Mandal, B., Kumar, P., 2022. Impact of mulching and nutrients on soil water balance and actual evapotranspiration of irrigated winter cabbage (Brassica oleracea var. capitata L.). Agricultural Water Management 263, 107456. 10.1016/j.agwat.2022.107456.

5. BMEL, Federal Ministry of Food and Agriculture, 2017. Verordnung über die Anwendung von Düngemitteln, Bodenhilfsstoffen, Kultursubstraten und Pflanzenhilfsmitteln nach den Grundsätzen der guten fachlichen Praxis beim Düngen (Düngeverordnung): DüV.

6. Bozzolo, A., Pecenka, J., Smith, A., 2025. Living Mulches, Rolled Cover Crops, and Plastic Mulch: Effects on Soil Properties, Weed Suppression, and Yield in Organic Strawberry Systems. PLANTS-BASEL 14. 10.3390/plants14213385.

7. Carvalho, H.D.R., Howard, A.M., Amoozegar, A., Crozier, C.R., Johnson, A.M., Heitman, J.L., 2024. Water vapor transport through bioenergy grass residues and its effects on soil water evaporation. Vadose Zone Journal 23, e20282. 10.1002/vzj2.20282.

8. Dix, B.A., Hauschild, M.E., Niether, W., Wolf, B., Gattinger, A., 2024. Regulating soil microclimate and greenhouse gas emissions with rye mulch in cabbage cultivation. Agriculture, Ecosystems & Environment 367, 108951. 10.1016/j.agee.2024.108951.

9. Fan, D., Jia, G., Wang, Y., Yu, X., 2023. The effectiveness of mulching practices on water erosion control: A global meta-analysis. Geoderma 438, 116643. 10.1016/j.geoderma.2023.116643.

10. Feifel, M., Durner, W., Hohenbrink, T.L., Peters, A., 2024. Effects of improved water retention by increased soil organic matter on the water balance of arable soils: A numerical analysis. Vadose Zone Journal 23, e20302. 10.1002/vzj2.20302.

11. Fér, M., Nikodem, A., Trejbalová, S., Klement, A., Pavlů, L., Kodešová, R., 2022. How various mulch materials can affect the soil hydro-physical properties. Journal of Hydrology and Hydromechanics 70, 269–275. 10.2478/johh-2022-0016.

12. Gardner, W.R., 1958. Some steady-state solutions of the unsaturated moisture flow equationwith application to evaporation from a water table. Soil Science 85, 228–232. 10.1097/00010694-195804000-00006.

13. Gomes, A., Gutierrez, D., Castaneda, S., Brennan, E., Smith, R., Fendorf, S., 2026. Nitrogen mineralization of cover crop residue depends on carbon-to-nitrogen ratio and soil temperature. Journal of environmental quality 55, e70107. 10.1002/jeq2.70107.

14. Groh, J., Diamantopoulos, E., Duan, X., Ewert, F., Herbst, M., Holbak, M., Kamali, B., Kersebaum, K.-C., Kuhnert, M., Lischeid, G., Nendel, C., Priesack, E., Steidl, J., Sommer, M., Pütz, T., Vereecken, H., Wallor, E., Weber, T.K., Wegehenkel, M., Weihermüller, L., Gerke, H.H., 2020. Crop growth and soil water fluxes at erosion-affected arable sites: Using weighing lysimeter data for model intercomparison. Vadose Zone Journal 19, e20058. 10.1002/vzj2.20058.

15. Hayden, Z.D., Ngouajio, M., Brainard, D.C., 2023. Rye–vetch residue quality and plastic mulch affect soil nitrogen dynamics in vegetable production systems. Agronomy Journal 115, 1463–1477. 10.1002/agj2.21318.

16. Hefner, M., Sradnick, A., Heistermann, K., 2026. Cabbage and celeriac yields were preserved by strip-tillage with rye mulch but reduced by clover living mulch due to effects on soil nitrogen, moisture and temperature. Plant Soil 527, 423–437. 10.1007/s11104-026-08491-x.

17. Hnilička, F., Koudela, M., Martinková, J., Svozilová, L., 2013. Effects of deficit irrigation and straw mulching on gas exchange of cucumber plants (Cucumis sativus L.). Acta Univ. Agric. Silvic. Mendelianae Brun. 60, 43–50. 10.11118/actaun201260030043.

18. Hunt, J.F., Honeycutt, C.W., Yarborough, D., 2010. Effect of Pine Bark Mulch on Lowbush Blueberry (Vaccinium angustifolium ) Water Demand. International Journal of Fruit Science 10, 390–415. 10.1080/15538362.2010.530117.

19. Igbadun, H.E., Oinganji, E., 2012. Crop coefficients and yield response factors for onion (Allium Cepa. L) under deficit irrigation and mulch practices in Samaru, Nigeria. Afr. J. Agric. Res. 7. 10.5897/AJAR12.689.

20. Jezdinský, A., Petříková, K., Slezák, K., Pokluda, R., 2013. Effect of drought stress and mycorrhizal inoculation on the growth, photosynthetic activity and water use efficiency of leek (Allium porrum L. ’Gigante Suizo’). Acta Univ. Agric. Silvic. Mendelianae Brun. 60, 101–108. 10.11118/actaun201260080101.

21. Jiang, R., Li, T., Liu, D., Fu, Q., Hou, R., Li, Q., Cui, S., Li, M., 2021. Soil infiltration characteristics and pore distribution under freezing–thawing conditions. The Cryosphere 15, 2133–2146. 10.5194/tc-15-2133-2021.

22. Jiang, S., Cui, N., Zheng, J., Fan, J., Zhang, F., 2024. Effects of different mulching technologies on rainfed maize field energy exchange and evapotranspiration partitioning in northwest China. Journal of Hydrology 645, 132085. 10.1016/j.jhydrol.2024.132085.

23. Jordán, A., Zavala, L.M., Gil, J., 2010. Effects of mulching on soil physical properties and runoff under semi-arid conditions in southern Spain. CATENA 81, 77–85. 10.1016/j.catena.2010.01.007.

24. Katroschan, K.-U., Hirthe, G., 2024. Nitrogen supply by cut-and-carry biomass for vegetable crops and subsequent cereals. Nutr Cycl Agroecosyst 129, 53–71. 10.1007/s10705-024-10357-6.

25. Kiremit, M.S., Arslan, H., 2018. Response of Leek (Allium porrum L.) to Different Irrigation Water Levels Under Rain Shelter. Communications in Soil Science and Plant Analysis 49, 99–108. 10.1080/00103624.2017.1421652.

26. Körner, T., Westram, M., Zinkernagel, J., 2026. Seasonal dynamics of soil water and nitrogen under annual organic soil amendments in organic vegetable production.

27. Lee, H., Calvin, K., Dasgupta, D., Krinner, G., Mukherji, A., Thorne, P.W., Trisos, C., Romero, J., Aldunce, P., Barrett, K., Blanco, G., Cheung, W.W., Connors, S., Denton, F., Diongue-Niang, A., Dodman, D., Garschagen, M., Geden, O., Hayward, B., Jones, C., Jotzo, F., Krug, T., Lasco, R., Lee, Y.-Y., Masson-Delmotte, V., Meinshausen, M., Mintenbeck, K., Mokssit, A., Otto, F.E., Pathak, M., Pirani, A., Poloczanska, E., Pörtner, H.-O., Revi, A., Roberts, D.C., Roy, J., Ruane, A.C., Skea, J., Shukla, P.R., Slade, R., Slangen, A., Sokona, Y., Sörensson, A.A., Tignor, M., van Vuuren, D., Wei, Y.-M., Winkler, H., Zhai, P., Zommers, Z., Hourcade, J.-C., Johnson, F.X., Pachauri, S., Simpson, N.P., Singh, C., Thomas, A., Totin, E., Arias, P., Bustamante, M., Elgizouli, I., Flato, G., Howden, M., Méndez-Vallejo, C., Pereira, J.J., Pichs-Madruga, R., Rose, S.K., Saheb, Y., Sánchez Rodríguez, R., Ürge-Vorsatz, D., Xiao, C., Yassaa, N., Alegría, A., Armour, K., Bednar-Friedl, B., Blok, K., Cissé, G., Dentener, F., Eriksen, S., Fischer, E., Garner, G., Guivarch, C., Haasnoot, M., Hansen, G., Hauser, M., Hawkins, E., Hermans, T., Kopp, R., Leprince-Ringuet, N., Lewis, J., Ley, D., Ludden, C., Niamir, L., Nicholls, Z., Some, S., Szopa, S., Trewin, B., van der Wijst, K.-I., Winter, G., Witting, M., Birt, A., Ha, M., Kim, J., Haites, E.F., Jung, Y., Stavins, R., Orendain, D.J.A., Ignon, L., Park, S., Park, Y., Reisinger, A., Cammaramo, D., Fischlin, A., Fuglestvedt, J.S., Matthews, J.R., Péan, C., 2023. IPCC, 2023: Climate Change 2023: Synthesis Report. Contribution of Working Groups I, II and III to the Sixth Assessment Report of the Intergovernmental Panel on Climate Change [Core Writing Team, H. Lee and J. Romero (eds.)]. IPCC, Geneva, Switzerland.

28. Liao, Y., Cao, H.-X., Liu, X., Li, H.-T., Hu, Q.-Y., Xue, W.-K., 2021. By increasing infiltration and reducing evaporation, mulching can improve the soil water environment and apple yield of orchards in semiarid areas. Agricultural Water Management 253, 106936. 10.1016/j.agwat.2021.106936.

29. Moret-Fernández, D., González-Cebollada, C., Latorre, B., Pérez, V., 2015. A modified hood infiltrometer to estimate the soil hydraulic properties from the transient water flow measurements. Journal of Hydrology 530, 554–560. 10.1016/j.jhydrol.2015.10.014.

30. Mulumba, L.N., Lal, R., 2008. Mulching effects on selected soil physical properties. Soil and Tillage Research 98, 106–111. 10.1016/j.still.2007.10.011.

31. Nimmo, J.R., Voss, P.R., 2023. Improved Calculation of Hydraulic Conductivity for Small Disk Tension Infiltrometers. Water Resources Research 59, e2022WR032475. 10.1029/2022wr032475.

32. Novák, V., Hlaváčiková, H., 2019. Soil-Water Retention Curve, in: Novák, V., Hlaváčiková, H. (Eds.), Applied Soil Hydrology, vol. 32. Springer International Publishing, Cham, pp. 77–96.

33. Olberz, M., Kahlen, K., Zinkernagel, J., 2018. Assessing the Impact of Reference Evapotranspiration Models on Decision Support Systems for Irrigation. Horticulturae 4, 49. 10.3390/horticulturae4040049.

34. Perdomo, J.A., Capó-Bauçà, S., Carmo-Silva, E., Galmés, J., 2017. Rubisco and Rubisco Activase Play an Important Role in the Biochemical Limitations of Photosynthesis in Rice, Wheat, and Maize under High Temperature and Water Deficit. Frontiers in plant science 8, 490. 10.3389/fpls.2017.00490.

35. Peters, A., Nehls, T., Schonsky, H., Wessolek, G., 2014. Separating precipitation and evapotranspiration from noise &ndash; a new filter routine for high-resolution lysimeter data. Hydrology and earth system sciences 18, 1189–1198. 10.5194/hess-18-1189-2014.

36. Qin, S., Zhang, Y., Jiao, X., Mo, Y., Gong, S., Gu, Z., Zhang, B., 2025. The Effect of Transparent/Black Film and Straw Mulching on Canopy Conductance in Maize. Plants 14. 10.3390/plants14182877.

37. Qin, S., Zhang, Y., Wang, J., Wang, C., Mo, Y., Gong, S., Zhang, B., 2024. Response of Leaf Gas Exchange Parameters to Mulching Materials in Wheat Field was Mediated by Stomatal Morphology and ABA Content. J Plant Growth Regul 43, 1985–1998. 10.1007/s00344-024-11240-y.

38. Ramos, T.B., Darouich, H., Pereira, L.S., 2024. Mulching effects on soil evaporation, crop evapotranspiration and crop coefficients: a review aimed at improved irrigation management. Irrig Sci 42, 525–539. 10.1007/s00271-024-00924-8.

39. Rashidovich, K.A., Obnosov, Y., Šimůnek, J., 2019. Minimizing Evaporation by Optimal Layering of Topsoil: Revisiting Ovsinsky’s Smart Mulching-Tillage Technology Via Gardner-Warrick’s Unsaturated Analytical Model and HYDRUS. Water Resources Research 55, 3606–3618. 10.1029/2018wr024025.

40. Rasoulzadeh, A., Bezaatpour, J., Azizi Mobaser, J., Fernández-Gálvez, J., 2025. Half-Century Review and Advances in Closed-Form Functions for Estimating Soil Water Retention Curves. Hydrology 12, 164. 10.3390/hydrology12070164.

41. Rossi, G., Beni, C., Neri, U., 2024. Organic Mulching: A Sustainable Technique to Improve Soil Quality. Sustainability 16, 10261. 10.3390/su162310261.

42. Schmidt, N., Zinkernagel, J., 2026. Seasonal soil water status, non-growing season percolation and nitrate leaching under experimentally redistributed precipitation in surface drip-irrigated onion on sandy loam: A three-year lysimeter study. Agricultural Water Management 333, 110654. 10.1016/j.agwat.2026.110654.

43. Sievers, T., Cook, R.L., 2018. Aboveground and Root Decomposition of Cereal Rye and Hairy Vetch Cover Crops. Soil Science Soc of Amer J 82, 147–155. 10.2136/sssaj2017.05.0139.

44. Singh, G., Dhakal, M., Yang, L., Kaur, G., Williard, K.W., Schoonover, J.E., Sadeghpour, A., 2020. Decomposition and nitrogen release of cover crops in reduced- and no-tillage systems. Agronomy Journal 112, 3605–3618. 10.1002/agj2.20268.

45. Thapa, R., Cabrera, M., Schomberg, H.H., Reberg-Horton, C., Poffenbarger, H., Mirsky, S.B., 2023. Chemical differences in cover crop residue quality are maintained through litter decay. PLOS ONE 18, e0289352. 10.1371/journal.pone.0289352.

46. Vanella, D., Guarrera, S., Ferlito, F., Longo-Minnolo, G., Milani, M., Pappalardo, G., Nicolosi, E., Giuffrida, A.G., Torrisi, B., Las Casas, G., Consoli, S., 2025. Effects of organic mulching and regulated deficit irrigation on crop water status, soil and yield features in an orange orchard under Mediterranean climate. The Science of the total environment 958, 177528. 10.1016/j.scitotenv.2024.177528.

47. Wang, C., Zhang, X., Wang, Y., Ma, B., 2023. Effects of straw mixed mulch length and coverage on infiltration, soil and water loss of Loess Plateau slopes. Land Degrad Dev 34, 2931–2944. 10.1002/ldr.4657.

48. Wang, D., Lin, J.Y., Sayre, J.M., Schmidt, R., Fonte, S.J., Rodrigues, J.L., Scow, K.M., 2022a. Compost amendment maintains soil structure and carbon storage by increasing available carbon and microbial biomass in agricultural soil – A six-year field study. Geoderma 427, 116117. 10.1016/j.geoderma.2022.116117.

49. Wang, F., Liu, Y., Liang, B., Liu, J., Zong, H., Guo, X., Wang, X., Song, N., 2022b. Variations in soil aggregate distribution and associated organic carbon and nitrogen fractions in long-term continuous vegetable rotation soil by nitrogen fertilization and plastic film mulching. Science of The Total Environment 835, 155420. 10.1016/j.scitotenv.2022.155420.

50. Wang, J., Zhang, Y., Gong, S., Di Xu, Snyder, R., Chen, Y., Zhao, Y., Yan, Q., 2018. Effects of straw mulching on microclimate characteristics and evapotranspiration of drip-irrigated winter wheat in North China Plain. International Journal of Agricultural and Biological Engineering 11, 122–131. 10.25165/j.ijabe.20181102.3192.

51. Waverijn, A., Vandewoestijne, E., Janssens, P., Vaerten, J., Hisette, N., Matthyssen, E., Hendrickx, M., Vanderborght, J., Diels, J., 2024. Optimizing drip irrigation strategy in leek (Allium ampeloprasum var. porrum ). Acta Hortic., 185–192. 10.17660/actahortic.2024.1398.25.

52. Webber, S.M., Bailey, A.P., Huxley, T., Potts, S.G., Lukac, M., 2022. Traditional and cover crop-derived mulches enhance soil ecosystem services in apple orchards. Applied Soil Ecology 178, 104569. 10.1016/j.apsoil.2022.104569.

53. Wiesler, F., Appel, T., Dittert, K., Ebertseder, T., Müller, T., Nätscher, L., Olfs, H.-W., Rex, M., Schweitzer, K., Steffens, D., Taube, F., Zorn, W., 2018. Phosphordüngung nach Bodenuntersuchung und Pflanzenbedarf. VDLUFA-Standpunkt. Verband Deutscher Landwirtschaftlicher Untersuchungs-und Forschungsanstalten (VDLUFA), Speyer. https://www.vdlufa.de/fachinformationen-35/standpunkte-des-vdlufa/.

54. Wooding, R.A., 1968. Steady Infiltration from a Shallow Circular Pond. Water Resources Research 4, 1259–1273. 10.1029/WR004i006p01259.

55. Xu, C., Leskovar, D.I., 2014. Growth, physiology and yield responses of cabbage to deficit irrigation. Hortic. Sci. 41, 138–146. 10.17221/208/2013-hortsci.

56. Ye, L., Xu, Y., Zhu, G., Zhang, W., Jiao, Y., 2024. Effects of Different Mulch Types on Farmland Soil Moisture in an Artificial Oasis Area. Land 13, 34. 10.3390/land13010034.

57. Zeitoun, R., Vandergeest, M., Vasava, H.B., Machado, P.V.F., Jordan, S., Parkin, G., Wagner-Riddle, C., Biswas, A., 2021. In-Situ Estimation of Soil Water Retention Curve in Silt Loam and Loamy Sand Soils at Different Soil Depths. Sensors (Basel, Switzerland) 21. 10.3390/s21020447.

